# *CHEK2* haploinsufficiency drives immune responsiveness in meningiomas

**DOI:** 10.64898/2026.12.09.771791

**Authors:** Heba Ali, Levi van Hijfte, Ningjia Zhou, Harrshavasan T.S Congivaram, Shashwat Tripathi, Abhinav Mahesh, Jianzhong Zhang, Yixiao Gao, Morgan Cook, Li Chen, Vivekanudeep Karri, Mateo Gomez, Kathleen McCortney, Alicia Steffens, Thomas K. Sears, Rishi Jain, Akash J. Patel, David R Raleigh, Osaama Khan, Karan S Dixit, Adam M. Sonabend, Pouya Jamshidi, Amy B Heimberger, Stephen T. Magill, Craig Horbinski, Dieter Henrik Heiland, Mark W. Youngblood, Crismita Dmello

## Abstract

Meningiomas are the most common primary central nervous system tumor in adults, and clinically aggressive tumors have limited therapeutic options once surgery and radiotherapy are exhausted. Despite increasing interest in immune checkpoint blockade (ICB), only a subset of meningioma patients derives durable benefit, highlighting the need to identify robust biomarkers and mechanistically defined therapeutic opportunities. Most high-grade meningiomas harbor loss of the *NF2* gene on chromosome 22q, frequently accompanied by co-deletion of nearby *CHEK2*. Here, we investigated whether *CHEK2* haploinsufficiency defines an immune-responsive meningioma state and whether *CHEK2* pathway inhibition can sensitize *CHEK2*-intact tumors to immunotherapy. CHEK2 copy-number loss was enriched in high-grade meningiomas and was associated with reduced CHEK2 expression, immune-enriched methylation subtypes, and immune-infiltrated transcriptional states. Bulk, single-cell, and spatial transcriptomic analyses linked *CHEK2*-low malignant-cell states with immune-activated transcriptional programs. Human meningioma tissue microarrays (TMA) were used to identify an inverse association between CHEK2 protein expression and CD8⁺ T cell infiltration. Genetic or pharmacologic CHEK2 perturbation in human and mouse meningioma cell lines and mouse meningioma slice cultures increased cytosolic DNA, activated the stimulator of interferon genes (STING) pathway, and increased MHC and PD-L1 expression. In an immunocompetent model, combined radiation, CHEK2 inhibition, and PD-1 blockade enhanced antitumor responses and markedly increased survival. These findings identify CHEK2 status as a candidate biomarker and therapeutic vulnerability for precision immunotherapy in aggressive meningiomas.

## INTRODUCTION

Meningiomas are the most common primary central nervous system (CNS) tumor in adults, accounting for approximately 40% of all primary CNS tumors^1–3^. Although most meningiomas are histologically benign and can be controlled with surgery and radiotherapy, a subset will recur, and may be refractory to current management approaches^4^. Higher grade meningiomas (WHO grade 2 and 3) are associated with increased rates of recurrence, and repeated surgical or radiotherapy approaches can lead to neurologic morbidity with limited therapeutic benefit. For patients with treatment-refractory disease, no consistently effective medical therapies have been established, underscoring the need for biologically informed, novel therapeutic strategies^5^.

Biallelic loss of the *NF2* gene, which encodes Merlin, is the most frequent genetic event in meningioma, and is particularly common in higher-grade and recurrent tumors^6,7^. DNA methylation profiling separates meningiomas into biologically and clinically distinct groups, including Merlin-intact, immune-enriched, and hypermitotic tumors^8–10^. These methylation classes capture differences in clinical outcome, cell-cycle activity, immune infiltration, and therapeutic vulnerabilities that are not fully explained by WHO grade alone^8–10^, and the latter two classes exhibit near universal loss of chromosome 22q (chr22q).

Similar to other CNS tumors, immune checkpoint blockade (ICB) has generated interest as a therapeutic strategy for aggressive meningiomas, particularly because high-grade tumors occasionally express PD-L1 and contain immune infiltration^11–13^. However, clinical responses to ICB have been variable. Phase 2 studies of nivolumab and pembrolizumab in recurrent high-grade meningiomas demonstrated disease control in only a subset of patients, highlighting both the promise and the limitations of unselected immunotherapy in this disease^11,12^. This may in part be due to a high degree of immunological heterogeneity in this tumor type^14–16^, whereby relevant targets and immune populations are only expressed at biologically meaningful levels in a subset of patients. These observations support the need to identify molecular biomarkers that can predict immune responsive meningiomas and guide rational combination approaches^11–13^. Indeed, a central barrier to effective immunotherapy in meningioma is establishing robust criteria that can be used to stratify patients into the most effective treatment regimens including identifying tumors already primed for immune response or amenable to immune sensitization.

The *CHEK2* gene (CHK2 protein) is located on chr22q, and encodes checkpoint kinase 2, a DNA damage response kinase activated downstream of ATM after DNA double-strand breaks^17^. *CHEK2* contributes to cell-cycle checkpoint control, DNA repair signaling, and genomic integrity^17,18^. In other cancers, single-allele *CHEK2* loss may result in haploinsufficiency, in which the remaining allele is insufficient to sustain normal *CHEK2* expression or function^19,20^. As this gene is almost always co-deleted with *NF2* in meningiomas, we reasoned that loss of chr22q could affect the levels or function of *CHEK2* as well. Reduced *CHEK2* activity may impair DNA damage checkpoint signaling, increase replication-associated stress, and promote the accumulation of damaged DNA in the cytosol ^21^. Cytosolic DNA can activate the cGAS-STING pathway, leading to TBK1-IRF3 signaling, type I interferon (IFN) responses, and downstream immune programs^22,23^. Consistent with this mechanism, loss of *CHEK2* in glioma models has been shown to enhance STING signaling and antigen-presentation programs, linking reduced *CHEK2* activity to increased tumor immune visibility^24^. We hypothesized that *CHEK2* haploinsufficiency identifies immune-responsive meningiomas, based on our prior work in glioma showing that tumor-intrinsic Chek2 depletion or inhibition activates STING signaling, enhances antigen presentation and PD-L1 expression, and sensitizes tumors to ICB^24^. Thus, endogenous CHEK2 (chr22q) loss may promote an immune inflammatory state, whereas pharmacologic inhibition of CHEK2 may sensitize tumors in which the CHEK2 locus is genomically intact. Given that radiotherapy activates CHEK2 signaling and is used to treat aggressive and recurrent meningiomas^25,26^, combining radiation with CHEK2 inhibition and PD-1 blockade may further enhance antitumor immunity^4^.

## RESULTS

### CHEK2 copy-number loss is associated with reduced CHEK2 expression and an immunologically reactive meningioma microenvironment

Chromosome 22q loss involving the *NF2* locus is the most common genomic alteration in meningiomas^6,7^. *CHEK2* is located on chromosome 22q12.1, approximately 861 kb from *NF2*, placing both genes within a region frequently affected by 22q loss (Fig. 1A). Tumors harboring 22q loss showed lower *CHEK2* expression relative to copy number neutral tumors (Fig. 1B). Consistent with this observation, regression analysis demonstrated a significant association between 22q loss and reduced *CHEK2* expression (β = −0.35, 95% confidence interval (CI), −0.53 to −0.17; *P* = 2.14 × 10^−4^; Table 1). In our institutional cohort, *CHEK2* loss was enriched in grade 2 and grade 3 tumors and in the immune-enriched and hypermitotic methylation groups (Fig. S1A), consistent with the known relationship of these features with chr22q loss. This finding was validated in an external UCSF and Baylor cohort in which *CHEK2* loss was enriched among high-grade tumors and was particularly frequent within the immune-enriched and hypermitotic methylation groups compared with Merlin-intact tumors (Fig. 1C).

**Fig. 1.**
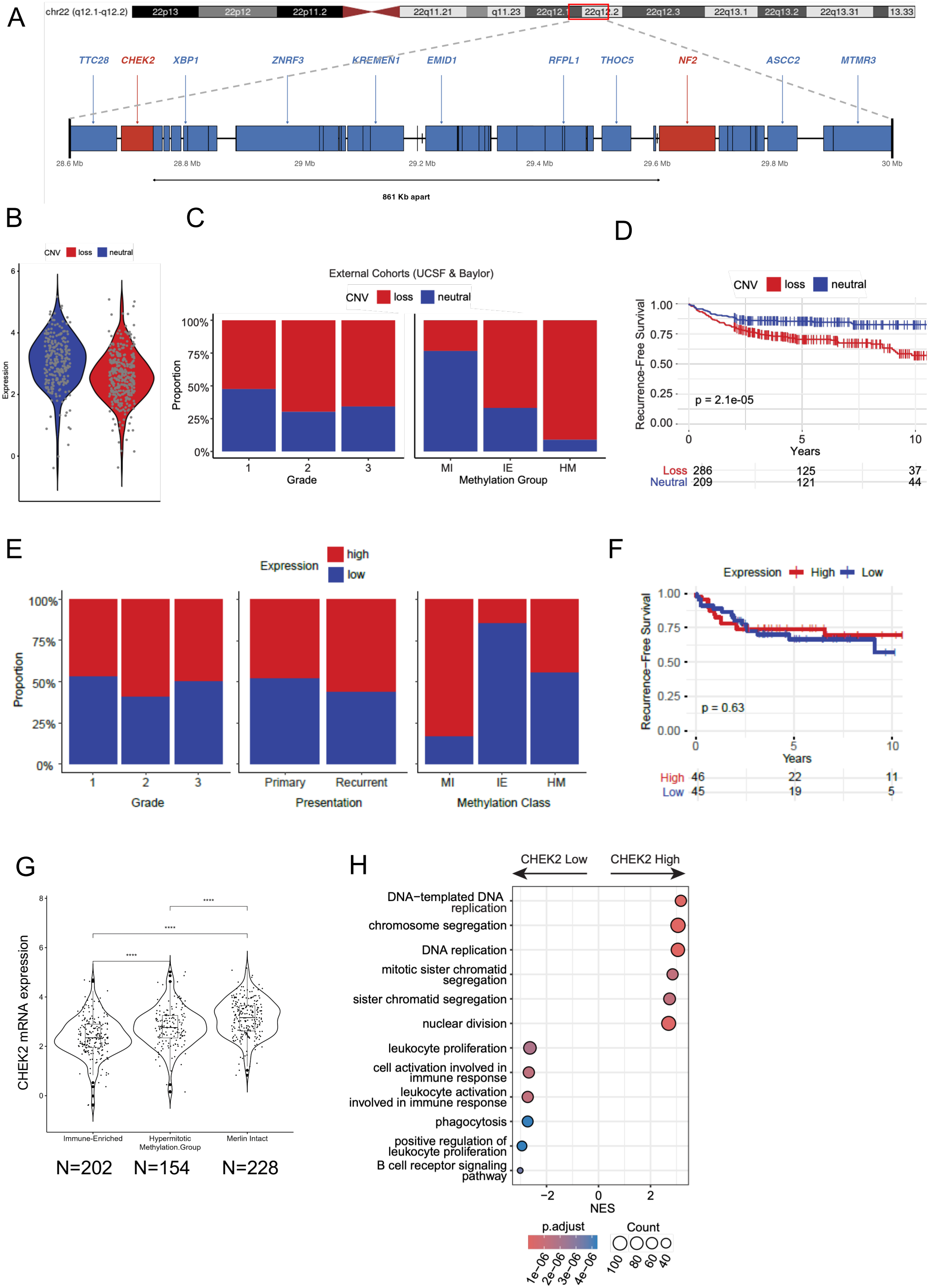
CHEK2 copy-number status and expression are associated with molecular and clinical features of meningiomas. **(A)** Genomic schematic of chromosome 22q showing the relative locations of the *CHEK2* and *NF2* genes. **(B)** Violin plots showing *CHEK2* transcript expression in meningiomas with chromosome 22q copy-number-neutral or copy-number-loss status. **(C)** Proportional distribution of *CHEK2* copy-number-loss and copy-number-neutral tumors across WHO grades and DNA methylation groups in the external UCSF and Baylor cohorts. **(D)** Kaplan–Meier analysis of recurrence-free survival stratified by *CHEK2* copy-number status in the external cohorts. **(E)** Distribution of CHEK2-high and CHEK2-low tumors across WHO grades, primary and recurrent presentation, and DNA methylation groups. **(F)** Kaplan–Meier analysis of recurrence-free survival stratified by CHEK2 protein expression. **(G)** Violin plots showing *CHEK2* transcript expression across the immune-enriched (n = 202), hypermitotic (n = 154), and Merlin-intact (n = 228) DNA methylation groups. **(H)** Gene Ontology enrichment analysis comparing CHEK2-low and CHEK2-high tumors. Positive normalized enrichment scores (NES) indicate enrichment in CHEK2-high tumors, whereas negative NES indicate enrichment in CHEK2-low tumors. Dot size represents gene count, and color indicates adjusted *P* values. IE, immune-enriched; HM, hypermitotic; MI, Merlin-intact; CNV, copy-number variation; WHO, World Health Organization.

**Table 1.** Association of CHEK2 expression with clinicopathological and molecular characteristics of meningiomas. Forest plot showing regression coefficients (β) for log₂-transformed *CHEK2* expression according to chromosome 22q status, WHO grade, tumor presentation (primary versus recurrent), and DNA methylation subgroup. Red squares represent regression coefficients, and horizontal lines indicate 95% confidence intervals (CIs). Sample sizes (N), β coefficients with 95% CIs, and *P* values are provided for each category relative to the indicated reference group. Negative β values indicate lower *CHEK2* expression relative to the reference group.

| Variable |  | N | ß: CHEK2 Expression (log2) |  | P−value |
|---|---|---|---|---|---|
| chr22q | neutral | 214 |  | Reference |  |
|  | loss | 299 |  | −0.35 (−0.53, −0.17) | 2.14e−04 |
| Grade | 1 | 350 |  | Reference |  |
|  | 2 | 133 |  | 0.17 (0.01, 0.34) | 3.53e−02 |
|  | 3 | 30 |  | 0.11 (−0.20, 0.42) | 4.78e−01 |
| Presentation | Primary | 422 |  | Reference |  |
|  | Recurrent | 91 |  | 0.26 (0.06, 0.45) | 9.97e−03 |
| Methylation Group | Merlin Intact | 189 |  | Reference |  |
|  | Hypermitotic | 141 |  | −0.24 (−0.48, −0.01) | 4.15e−02 |
|  | Immune−Enriched | 183 |  | −0.63 (−0.82, −0.44) | 1.41e−10 |

Patients whose tumors harbored *CHEK2* loss had shorter recurrence-free survival relative to patients with copy-number–neutral tumors in both the Northwestern cohort (P = 0.018; Fig. S1B) and the external cohorts (P = 2.1 × 10⁻⁵; Fig. 1D) thereby supporting a relationship between *CHEK2* copy-number loss and increased risk of recurrence across independent patient cohorts. As nearly all CHEK2 loss meningiomas also have NF2/chr22q loss, and this latter event is known to be associated with poor outcome, we next evaluated *CHEK2* expression independently of copy number status. The distribution of CHEK2-high and CHEK2-low tumors varied across WHO grade, presentation status, and DNA methylation class (Fig. 1E). Regression analysis showed modestly higher *CHEK2* expression in grade 2 compared with grade 1 tumors (β = 0.17, 95% CI, 0.01 to 0.34; P = 0.035), whereas the difference between grade 3 and grade 1 tumors was not significant (β = 0.11, 95% CI, −0.20 to 0.42; P = 0.478; Table 1). Recurrent tumors also showed higher *CHEK2* expression relative to primary tumors (β = 0.26, 95% CI, 0.06 to 0.45; P = 0.010; Table 1). However, CHEK2-high and CHEK2-low tumors did not differ significantly in recurrence-free survival (P = 0.63; Fig. 1F), indicating that *CHEK2* expression is not prognostic. The strongest association with *CHEK2* expression was observed across molecularly defined methylation classes. *CHEK2* expression was lowest in immune-enriched tumors, intermediate in hypermitotic tumors, and highest in Merlin-intact tumors (in which chr22q is typically intact) (Fig. 1G). Relative to Merlin-intact tumors, *CHEK2* expression was reduced in the hypermitotic group (β = −0.24, 95% CI, −0.48 to −0.01; *P* = 0.042) and markedly reduced in the immune-enriched group (β = −0.63, 95% CI, −0.82 to −0.44; *P* = 1.41 × 10⁻^10^; Table 1). To determine whether these expression states were associated with distinct biological programs, we compared transcriptional pathways between CHEK2-low and CHEK2-high tumors. CHEK2-high tumors were enriched for pathways related to DNA replication, chromosome segregation, mitotic sister chromatid segregation, and nuclear division, consistent with increased proliferative and cell-cycle activity (Fig. 1H). In contrast, CHEK2-low tumors exhibited enrichment of immune-associated processes, including leukocyte proliferation, leukocyte activation involved in immune responses, phagocytosis, and B cell receptor signaling (Fig. 1H). Collectively, these findings suggest that low *CHEK2* expression may identify a subset of meningiomas characterized by an immunologically permissive tumor microenvironment.

### Tumor cell-intrinsic CHEK2 expression is inversely correlated with pro-inflammatory immune neighborhoods

Single-nucleus RNA-sequencing (snRNA-seq) data from 26 meningioma samples^27^ was analyzed to define immune reactivity as a function of *CHEK2* status (Fig. 2A). Given the sparse detection of *CHEK2* transcripts in snRNA-seq data, scVI-inferred *CHEK2* expression was used to estimate cell-intrinsic CHEK2 levels across all cell populations. Inferred *CHEK2* expression was specifically enriched in a subset of tumor cells (Fig. 2B). To discern between CHEK2-related biological patterns, tumor cells were split into tertiles according to *CHEK2* expression, defined as *CHEK2*-low, *CHEK2*-middle and *CHEK2*-high fractions (Fig. 2C). CHEK2-high cell fraction showed a modest positive trend related to the WHO grade (Fig. S2A). Differential gene expression analysis of pseudobulk profiles from CHEK2-low and CHEK2-high malignant cells identified genes associated with relative CHEK2 expression states (Fig. 2D). CHEK2-low malignant cells exhibited increased expression of antigen-presentation-associated genes such as CD74, HLA-DRA, HLA-DPA1, HLA-DPB1, HLA-DRB1, and HLA-DMB, whereas CHEK2-high malignant cells showed elevated expression of genes associated with cell proliferation and cell-cycle regulation including DIAPH3, ATAD2, SPC25, AURKB, EZH2, and CDK1 (Fig. 2D). Gene set enrichment analysis (GSEA) further revealed that CHEK2-high malignant cells were enriched for E2F targets, G2/M checkpoint, and mitotic spindle pathways. In contrast, CHEK2-low malignant cells exhibited enrichment of immune- and inflammation-associated pathways, including IFN-α and IFN-γ responses, IL-6/JAK/STAT3 signaling, and allograft rejection (Fig. 2E). Across tumors, samples enriched for *CHEK2*-high malignant cells negatively correlated with tumor associated macrophages (TAM) and T cell abundance, (Fig. 2F, G).

**Fig. 2.**
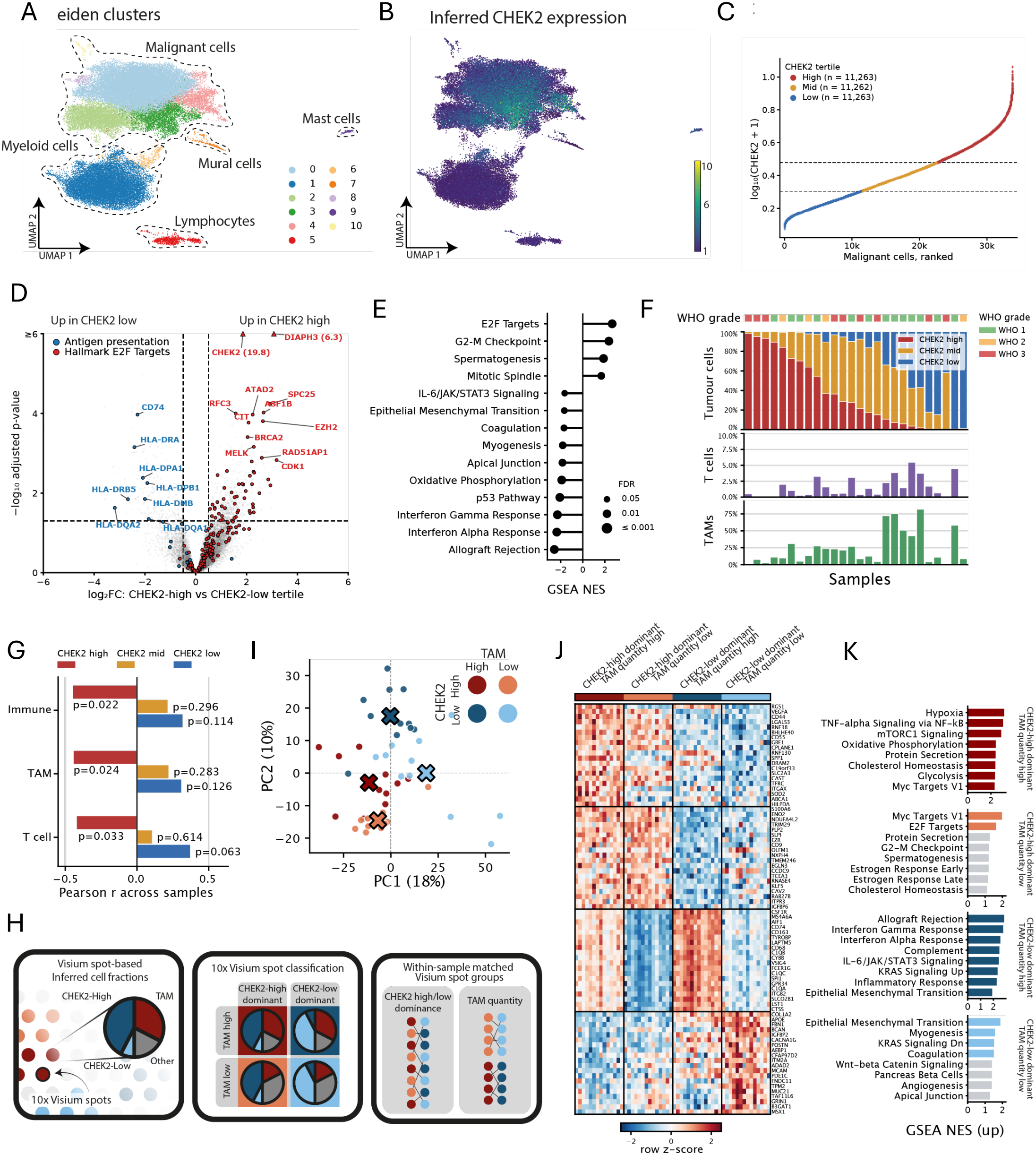
Tumor cell-intrinsic CHEK2 expression is associated with malignant-cell transcriptional states and spatial immune contexture in meningioma. **(A)** UMAP visualization of integrated snRNA-seq data from 26 previously published meningioma specimens (reference 27), annotated by Leiden clusters and major cell populations. (B) UMAP visualization of scVI-inferred *CHEK2* expression across the integrated snRNA-seq dataset. (C) Ranked distribution of scVI-inferred *CHEK2* expression across malignant cells. Cells were stratified into lower (CHEK2-low, *n* = 11,263), middle (CHEK2-mid, *n* = 11,262), and upper (CHEK2-high, *n* = 11,263) expression tertiles. **(D)** Volcano plot showing differentially expressed genes between CHEK2-high and CHEK2-low malignant cells. Selected antigen-presentation-associated and proliferation-associated genes are labeled. **(E)** Gene set enrichment analysis (GSEA) comparing CHEK2-high and CHEK2-low malignant cells. Positive normalized enrichment scores (NES) indicate enrichment in CHEK2-high malignant cells, whereas negative NES indicate enrichment in CHEK2-low malignant cells. **(F)** Sample-level distribution of CHEK2-defined malignant-cell states, WHO grade, and inferred T cell and TAM fractions. **(G)** Pearson correlation analysis between the proportions of CHEK2-defined malignant-cell states and total immune-cell, TAM, and T cell fractions across snRNA-seq samples. **(H)** Schematic illustrating the within-sample matching strategy for Visium spatial spots based on cell2location-inferred CHEK2-defined malignant-cell predominance and local TAM abundance. **(I)** Principal component analysis of sample-wise pseudobulk expression profiles from matched CHEK2/TAM-defined spatial spot groups. **(J)** Heatmap showing differentially expressed genes across CHEK2/TAM-defined spatial spot groups. Colors represent row-scaled expression (z-scores), and black boxes delineate gene modules associated with specific spatial states. **(K)** GSEA showing pathways enriched in each CHEK2/TAM-defined spatial group.

Visium spatial transcriptomic maps showed the inferred spatial localization of CHEK2-high malignant cells, CHEK2-low/mid malignant cells, TAMs, and T cells within the same meningioma section (Fig. S2B). Consistent with the snRNA-seq data, there was an inverse correlation between relative CHEK2-high malignant-cell abundance and TAM abundance (Fig. S2C). The bivariate Moran’s I was used to assess spatial co-localization between CHEK2-defined malignant cell states and immune cell populations (Fig. S2D, E). CHEK2-low/mid tumor cells showed a modest increase colocalization with TAMs and T cells that varied across samples (Fig. S2D, E). Next, the transcriptional programs within the TAMs colocalizing with the tumor cells was assessed based on the following categories: CHEK2-high/TAM-high; CHEK2-high/TAM-low; CHEK2-low/TAM-high; and CHEK2-low/TAM-low. Here, CHEK2-high/low refers to the predominant tumor cell state, whereas TAM-high/low refers to TAM quantity (Fig. 2H). To ensure that intra-sample Visium spot selection was comparable, we matched spots within samples (Fig. S2F-H) thereby allowing comparison of transcriptional programs associated with tumor-cell CHEK2 state while accounting for local TAM abundance. Pseudobulk of the spatially defined Visium clusters showed partial separation of all four clusters within a principle component analysis (PCA), indicating an interplay between co-localized CHEK2 tumor cell states and the local TAM populations (Fig. 2I). Differential expression analysis across the four spatial groups identified distinct gene modules associated with CHEK2 expression and local TAM abundance (Fig. 2J). CHEK2-high/TAM-high regions exhibited increased expression of genes associated with hypoxia, angiogenesis, and tumor progression such as VEGFA, CD44, SLC2A3, and HILPDA. In contrast, CHEK2-low/TAM-high regions showed elevated expression of myeloid and immune-associated genes, including CSF1R, AIF1, CD74, CD68, C1QA, and C1QB, consistent with an immune-enriched tumor microenvironment (TME). CHEK2-low/TAM-low regions displayed increased expression of genes associated with extracellular matrix organization and tissue remodeling such as COL1A2, FN1, and POSTN (Fig. 2J). Gene set enrichment analysis further showed that CHEK2-low/TAM-high regions were specifically enriched for inflammatory pathways, including IFN-γ response, IFN-α response, complement and IL6/JAK/STAT3 signaling (Fig. 2K). In contrast, CHEK2-high/TAM-high regions were enriched for pathways unrelated to immune response. This suggests that the specific co-localization of CHEK2-low tumor cells with TAMs foster a pro-inflammatory TME. These findings identify CHEK2-low/TAM-high regions as immune-inflammatory spatial niches and support a spatial association between reduced tumor cell *CHEK2* expression and local immune activation.

### Genetic depletion of CHEK2 promotes inflammatory transcriptional reprogramming in meningiomas

To determine whether CHEK2 loss alters tumor cell-intrinsic transcriptional programs, we generated CHEK2-deficient meningioma models using human IOMM-Lee and CH157-MN cells and mouse MGS1 cells. Baseline CHEK2 protein expression was examined across patient-derived primary meningioma cell cultures and tumor tissues, with U87 glioblastoma cells included as a positive control (Fig. S3A to E). Immunoblot analyses revealed heterogeneous CHEK2 protein abundance across these specimens. Genetic depletion of CHEK2 markedly reduced CHEK2 protein expression compared with non-targeting control (NTC) cells, as confirmed by immunoblotting in all three meningioma models (Fig. 3A to C). To characterize the transcriptional consequences of CHEK2 deficiency, we performed RNA sequencing (RNA-seq) of human CH157-MN CHEK2 KO and NTC cells. Gene set enrichment analysis (GSEA) revealed enrichment of multiple immune-inflammatory pathways following CHEK2 deletion, including TNF-α signaling via NF-κB, inflammatory response, interferon-γ response, interferon-α response, and complement signaling (Fig. 3D). Additional enriched pathways included MYC targets V1, TGF-β signaling, oxidative phosphorylation, and KRAS signaling, indicating broader transcriptional reprogramming associated with CHEK2 loss. Consistent with these findings, differential expression analysis identified increased expression of inflammatory and immune-regulatory genes, including PTGS2, EREG, CXCL3, CXCL11, IL6, and SOCS1, alongside alterations in genes involved in cellular signaling and stress responses (Fig. 3E). Immunoblot analysis further demonstrated reduced phosphorylated CHEK2 and increased phosphorylated STING in CHEK2-deficient IOMM-Lee and CH157-MN cells (Fig. S3F), supporting an association between CHEK2 depletion and altered innate immune signaling. These findings indicate that tumor-intrinsic CHEK2 loss promotes immune-inflammatory transcriptional reprogramming in meningioma cells.

**Fig. 3.**
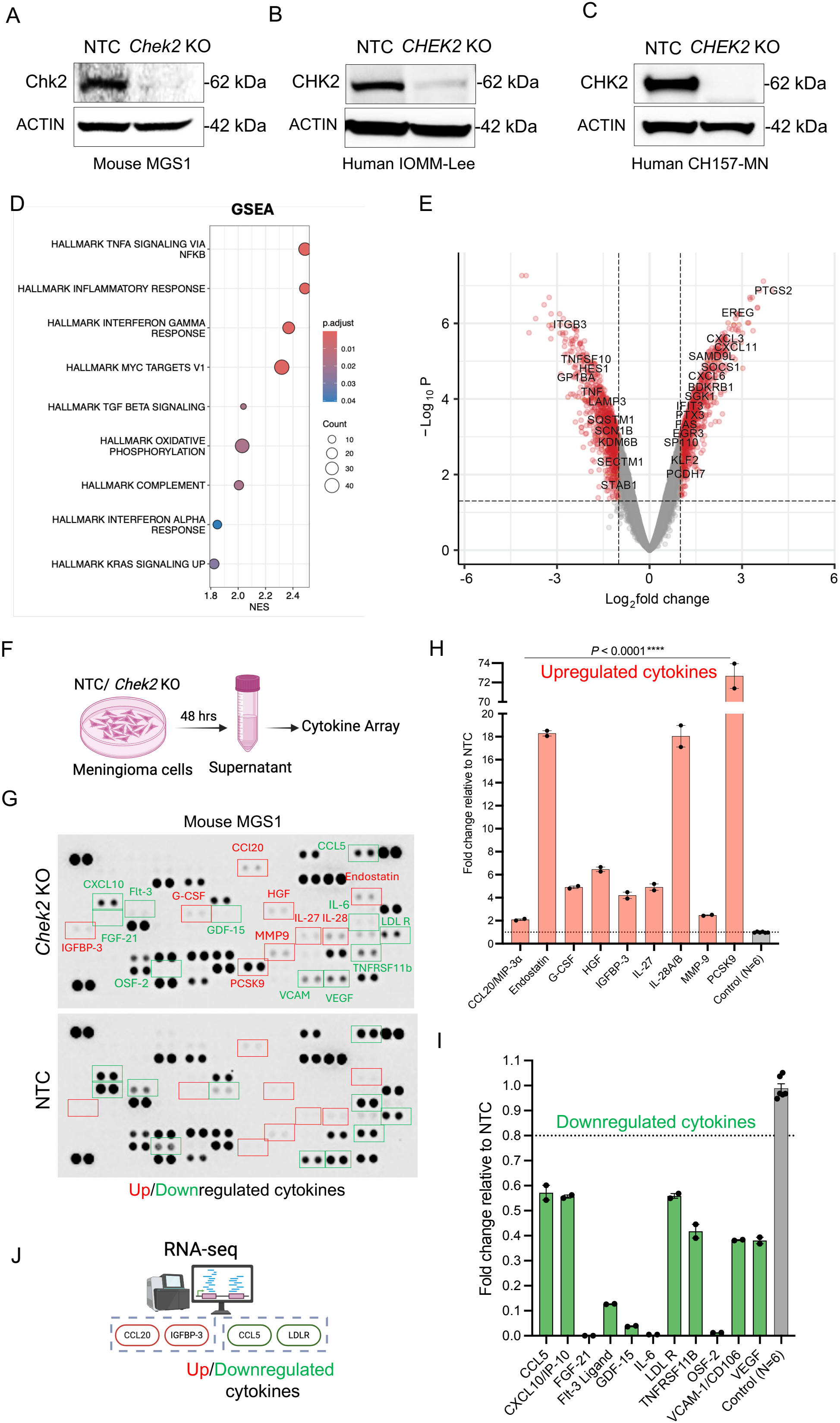
CHEK2 loss alters inflammatory transcriptional programs and cytokine secretion in meningioma cells. **(A to C)** Immunoblot validation of CHEK2 knockout in mouse MGS1 (A), human IOMM-Lee (B), and human CH157-MN (C) meningioma cells. **(D)** Gene set enrichment analysis showing enriched Hallmark pathways in CHEK2-deficient meningioma cells. Dot size represents gene count, and color indicates adjusted *P* values. **(E)** Volcano plot showing differentially expressed genes between *Chek2* KO and NTC meningioma cells. Selected differentially expressed genes are labeled. **(F)** Experimental schematic of conditioned medium collection from MGS1 NTC and *Chek2* KO cells after 48 hours for cytokine array analysis. **(G)** Representative cytokine array membranes showing differential abundance of secreted factors in MGS1 *Chek2* KO and NTC cells. Red and green boxes indicate increased and decreased abundance, respectively. **(H and I)** Quantification of secreted factors with increased (H) or decreased (I) abundance in *Chek2* KO cells, expressed as fold change relative to NTC cells. **(J)** Schematic showing secreted factors with concordant changes in cytokine array and RNA-sequencing analyses. Data are presented as mean ± SEM. Data are presented as mean ± SEM. Statistical significance was assessed using one-way ANOVA (H and I).

Given the enrichment of inflammatory transcriptional programs, we next investigated whether CHEK2 loss alters the tumor-derived secretome. Conditioned media from NTC and Chek2 KO mouse MGS1 meningioma cells were collected after 48 hours and analyzed using cytokine arrays (Fig. 3F). CHEK2 deficiency substantially altered the secretion of multiple cytokines and soluble factors (Fig. 3G). Quantitative analysis revealed increased abundance of CCL20/MIP-3α, endostatin, G-CSF, HGF, IGFBP-3, IL-27, IL-28A/B, MMP-9, and PCSK9 in Chek2 KO cells compared with NTC cells (Fig. 3H). Conversely, CHEK2 deletion reduced the abundance of several factors, including CCL5, CXCL10/IP-10, FGF-21, Flt-3 ligand, GDF-15, IL-6, LDLR, TNFRSF11B, periostin (OSF-2), VCAM-1/CD106, and VEGF (Fig. 3I). These findings indicate that CHEK2 loss induces selective remodeling of the meningioma secretome, affecting factors involved in immune-cell recruitment, inflammatory signaling, angiogenesis, and extracellular matrix remodeling rather than uniformly enhancing pro-inflammatory cytokine production.

To further investigate the relationship between transcriptional and secretory changes associated with CHEK2 deficiency, we compared the cytokine-array findings from mouse MGS1 cells with RNA-seq data from human CH157-MN cells. This cross-model analysis highlighted four concordantly regulated candidates, including CCL20 and IGFBP-3 among the upregulated factors and CCL5 and LDLR among the downregulated factors (Fig. 3J). These findings suggest that CHEK2 depletion influences overlapping immune-regulatory and secretory pathways across human and murine meningioma models, although the magnitude and direction of individual cytokine responses may vary between cellular contexts.

To assess the clinical relevance of CHEK2-associated inflammatory regulation, we next examined CHEK2 protein expression in patient-derived primary meningioma cells and tumor tissues. Immunoblot analysis revealed heterogeneous CHEK2 protein abundance across primary meningioma cell cultures and patient tumor specimens (Fig. S3A to D). Immunohistochemical analysis further demonstrated variable CHEK2 expression across individual tumors, with representative hematoxylin and eosin (H&E), CHEK2, phosphorylated CHEK2, and CD8 staining shown in Fig. S4D and E. To further characterize CHEK2 expression in a larger patient cohort, we analyzed two meningioma tissue microarrays (TMAs), comprising 42 tumor cores (21 per TMA; Fig. S4A and B). Quantitative analysis revealed substantial intertumoral heterogeneity in CHEK2 expression, with the percentage of CHEK2-positive tumor cells varying considerably across specimens (Fig. S4C). These findings demonstrate heterogeneous CHEK2 protein expression across human meningioma specimens, consistent with the variability observed in patient-derived primary cell cultures. Additionally, our analysis suggests that tumor-intrinsic CHEK2 depletion induces immune-inflammatory transcriptional reprogramming and selectively remodels the tumor-derived secretome, affecting factors involved in inflammatory signaling, immune-cell recruitment, angiogenesis, and extracellular matrix remodeling. The heterogeneous expression of CHEK2 across human meningioma specimens further highlights its variable abundance in clinical tumors.

### CHEK2 depletion activates STING signaling resulting in increased MHC class I and PD-L1 expression in meningioma cells

To investigate the mechanisms underlying the immune inflammatory transcriptional programs associated with CHEK2 deficiency, the effects of genetic and pharmacologic CHEK2 perturbation on immune signaling in meningioma cells was determined. Because CHEK2 is a key regulator of the DNA damage response and genomic stability^17,18^, we hypothesized that CHEK2 loss may promote cytosolic DNA accumulation and activate STING-associated innate immune signaling. To ascertain if CHEK2 modulation would alter immune marker expression, human IOMM-Lee meningioma cells were treated with prexasertib (0.3 μM), a dual CHK1/CHK2 inhibitor for 24 hours, followed by flow cytometric analysis (Fig. 4A). Prexasertib treatment significantly increased surface expression of PD-L1, HLA-A/B/C (MHC class I), and HLA-DR (MHC class II) compared with untreated controls (Fig. 4B). Consistent with these findings, Chek2 knockout increased MHC-II and PD-L1 expression relative to non-targeting controls in MGS1 cells (Fig. S5A). To investigate the contribution of STING signaling to the immune phenotype associated with CHEK2 deficiency, Chek2/Sting double-knockout mouse MGS1 meningioma cells were created. Immunoblotting confirmed reduced STING protein expression in Sting knockout and Chek2/Sting double-knockout cells, alongside reduced CHEK2 expression in Chek2 knockout cells (Fig. 4C). Flow cytometric analysis demonstrated that Sting deletion in Chek2-deficient cells significantly reduced surface MHC-I, MHC-II, and PD-L1 expression compared with Chek2 knockout controls (Fig. 4D). Because accumulation of cytosolic double-stranded DNA (dsDNA) can trigger STING-dependent innate immune signaling, the dsDNA distribution in Chek2-deficient MGS1 cells was determined. Immunofluorescence staining revealed increased extranuclear dsDNA-associated signals in Chek2 knockout cells compared with non-targeting controls (Fig. 4E). Quantification demonstrated a significant increase in the percentage of dsDNA-positive cells following Chek2 deletion (Fig. 4F).

**Fig. 4.**
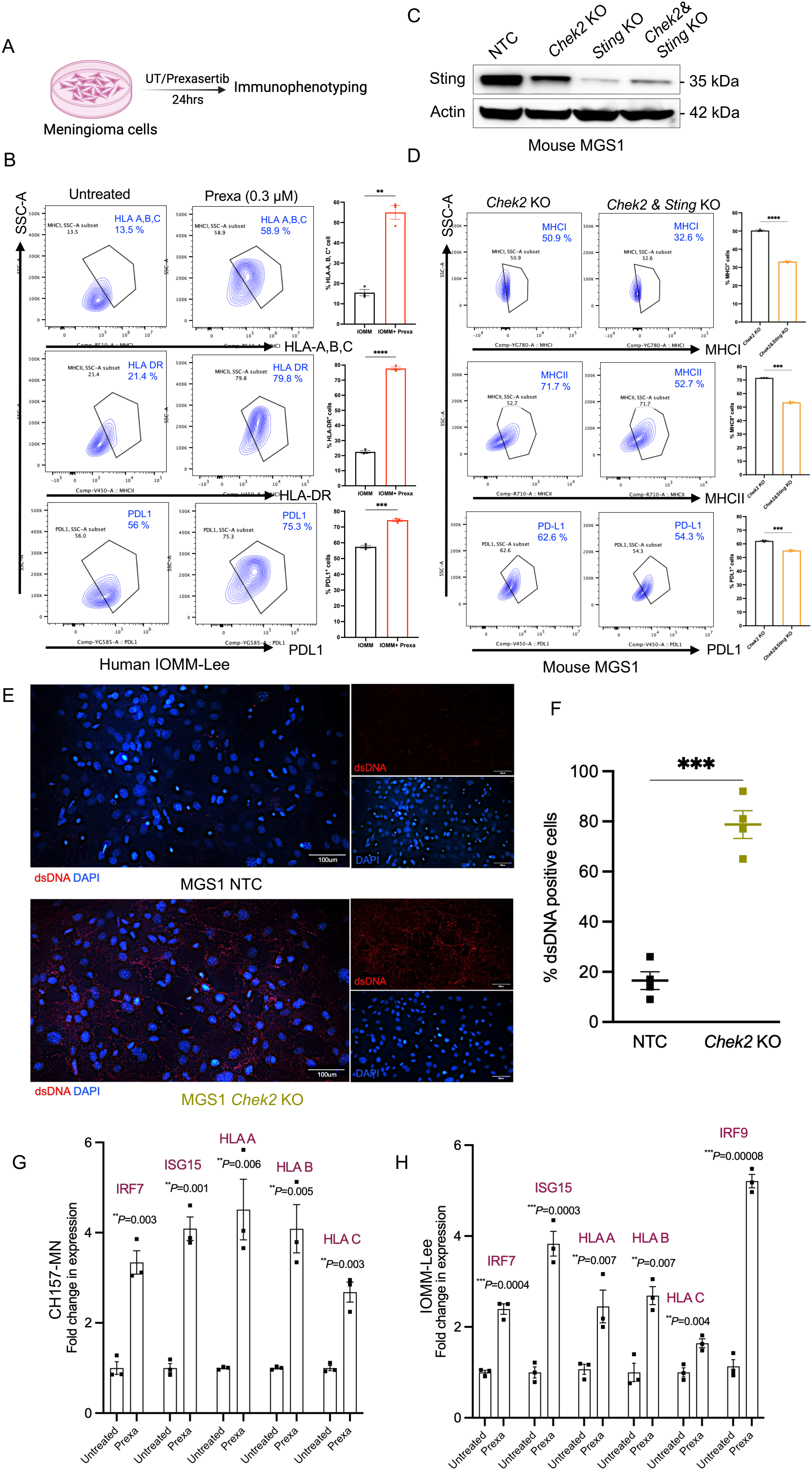
Genetic and pharmacological targeting of CHEK2 promotes extranuclear dsDNA accumulation and STING-associated immune signaling in meningioma cells. **(A)** Experimental schematic of prexasertib treatment followed by immunophenotyping. (B) Representative flow cytometry plots and quantification of HLA-A/B/C (MHC-I), HLA-DR (MHC-II), and PD-L1 expression in human IOMM-Lee meningioma cells treated with or without prexasertib (0.3 μM) for 24 hours. (C) Immunoblot analysis of STING expression in MGS1 NTC, *Chek2* KO, *Sting* KO, and *Chek2/Sting* double-KO cells. Actin served as the loading control. (D) Representative flow cytometry plots and quantification of MHC-I, MHC-II, and PD-L1 expression in *Chek2* KO and *Chek2/Sting* double-KO MGS1 cells. (E and F) Representative immunofluorescence images (E) and quantification (F) of cells positive for extranuclear double-stranded DNA (dsDNA) in MGS1 NTC and *Chek2* KO cells. dsDNA is shown in red and nuclei were counterstained with DAPI (blue). Scale bars, 100 μm. (G and H) RT-qPCR analysis of *IRF7*, *ISG15*, *HLA-A*, *HLA-B*, and *HLA-C* expression in CH157-MN (G) and IOMM-Lee (H) cells, including *IRF9* in IOMM-Lee cells, following prexasertib treatment. Data are presented as mean ± SEM. Statistical significance was assessed using unpaired two-tailed *t* tests (B, D, and F) and multiple unpaired *t* tests (G and H).

To further characterize the immune transcriptional response to CHEK2 loss, RT-qPCR analysis was performed in human CH157 and IOMM-Lee meningioma cells. CHEK2 knockout increased expression of the interferon-responsive genes IRF7 and ISG15, together with the MHC class I genes HLA-A, HLA-B, and HLA-C in CH157 cells (Fig. 4G). Similar transcriptional changes were observed in IOMM-Lee cells, including increased expression of IRF7, ISG15, HLA-A, HLA-B, HLA-C, and IRF9 (Fig. 5H). In MGS1 cells, *Chek2* deletion increased the expression of *Ifna*, *Tnfa*, *Ifng*, and *Pdl1* following IFN-γ stimulation (Fig. S5B). Under unstimulated conditions, *Chek2*-deficient MGS1 cells also exhibited increased *Ifna*, *Ifnb*, *Irf7*, *Isg15*, and *Pdl1* expression (Fig. S5C), indicating that the immune transcriptional response extends across human and mouse meningioma models. Together, these results suggest that activation of the STING pathway and the downstream type I IFN response may contribute to the pro-inflammatory phenotype induced by CHEK2 depletion.

**Fig. 5.**
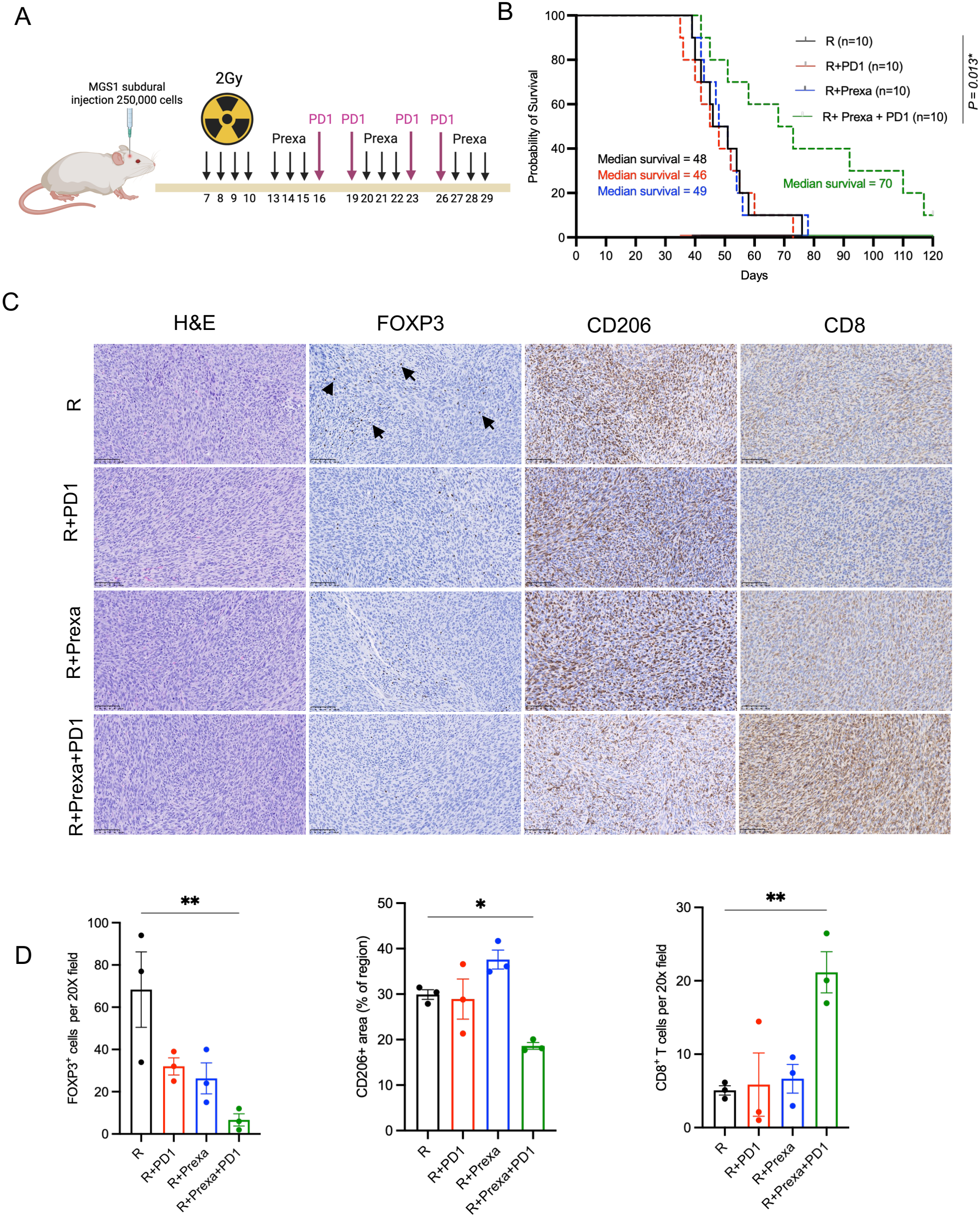
Therapeutic assessment of prexasertib and PD-1 blockade in an orthotopic meningioma model. (**A**) Treatment schematic for the immunocompetent orthotopic MGS1 meningioma model receiving radiation alone or in combination with prexasertib, anti-PD-1, or both. (**B**) Kaplan-Meier survival analysis of mice treated as indicated in (A) (*n* = 10 mice per group). (**C**) Representative H&E and immunohistochemical staining for FOXP3, CD206, and CD8 in tumors from the indicated treatment groups. (**D**) Quantification of FOXP3⁺ cells per 20× field, CD206-positive staining area as a percentage of the region of interest (ROI), and CD8⁺ T cells per 20× field. Data are presented as mean ± SEM, with individual data points representing independent tumors (*n* = 3 biological replicates per group). Survival was analyzed using the log-rank test (B), and immunohistochemical quantification was analyzed using one-way ANOVA (D). R, radiation; Prexa, prexasertib; PD1, anti-PD-1.

### Combination therapy of prexasertib and PD-1 blockade shows efficacy in the context of radiation

Given the findings that CHEK2 deficiency promotes inflammatory signaling and enhances antigen-presentation-associated markers, whether pharmacologic checkpoint kinase inhibition could improve responses to PD-1 blockade in CHEK2-intact meningiomas was investigated. Because radiotherapy induces DNA damage and activates checkpoint signaling pathways including ATM-CHEK2^28^, we further hypothesized that combining radiation with checkpoint kinase inhibition could enhance tumor immune responsiveness. As such, prexasertib in combination with PD-1 blockade, with or without radiotherapy was evaluated in an immune competent mice bearing MGS1 meningioma^29,30^ (Fig. S6A). Prexasertib in combination with anti PD-1 increased median survival from 36 days in control mice to 46 days, whereas the addition of radiotherapy further increased median survival to 55 days (Fig. S6B). Although this preliminary experiment was not sufficiently powered to establish the additional benefit of radiotherapy, the observed survival benefit provided a rationale for further evaluating the triple combination (Fig. 5A). Mice receiving radiotherapy alone, radiotherapy plus anti PD-1, or radiotherapy plus prexasertib exhibited median survivals of 48, 46, and 49 days, respectively. In contrast, triple-combination therapy significantly prolonged median survival to 70 days (*P* = 0.013; Fig. 5B), demonstrating a survival advantage over the comparator treatment groups.

To independently investigate the contribution of tumor-intrinsic CHEK2, the effect of genetic *Chek2* deletion on tumor progression *in vivo* were evaluated. Mice bearing *Chek2*-deficient MGS1 tumors exhibited significantly prolonged survival compared with those bearing non-targeting control tumors (median survival, 68 versus 53 days; *P* = 0.007; Fig. S6C and D). These findings further support the role of tumor-intrinsic CHEK2 in promoting meningioma progression. To determine whether the survival benefit was accompanied by changes in the TME, histological and immunohistochemical analyses of treated MGS1 tumors was performed. Representative staining for FOXP3, CD206, and CD8 revealed distinct immune cell distributions across treatment groups (Fig. 5C). Quantitative analysis demonstrated that triple-combination therapy significantly reduced FOXP3⁺ regulatory T cell abundance and CD206-positive staining compared to radiotherapy monotherapy, while markedly increasing intratumoral CD8⁺ T cell infiltration (Fig. 5D). These findings indicate that the improved therapeutic response was accompanied by a shift in the TME characterized by reduced regulatory T cell representation, decreased CD206-associated myeloid staining, and enhanced cytotoxic T cell infiltration. Collectively, these results demonstrate that combining radiotherapy, checkpoint kinase inhibition, and PD-1 blockade significantly extends survival in an immunocompetent meningioma model and is associated with remodeling of the TME toward a less immunosuppressive, CD8⁺ T cell enriched state.

### *Ex vivo* CHEK2 inhibition plus anti-PD-1 treatment enhances CD8⁺ T cell abundance in organotypic brain tumor slice cultures from MGS1-bearing FVB mice

To further evaluate the therapeutic effects in an *ex vivo* setting, tumor slice cultures from mouse MGS1 meningiomas were established (Fig. 6A). Tumor slices were treated with either isotype IgG control, anti-PD-1, prexasertib (CHEK2i), or the combination of prexasertib and anti-PD-1, followed by histological and immunohistochemical analyses (Fig. 6B). Representative H&E and immunohistochemical staining showed differences in cleaved caspase-3 (CC3), CHEK2, and CD8 across treatment groups (Fig. 6C). Quantitative analysis revealed that combination treatment significantly increased CC3-positive staining in the tumor cells compared with IgG and anti-PD-1 treatment alone, indicating treatment enhanced apoptosis-associated activity (Fig. 6D). In addition, combined treatment significantly reduced the number of CHEK2-positive cells and increased CD8⁺ T cell abundance compared with IgG controls (Fig. 6D). These results complement the *in vivo* findings and provide additional evidence that combined checkpoint kinase inhibition and PD-1 blockade induces cell death and immune related changes in meningioma tissue.

**Fig. 6.**
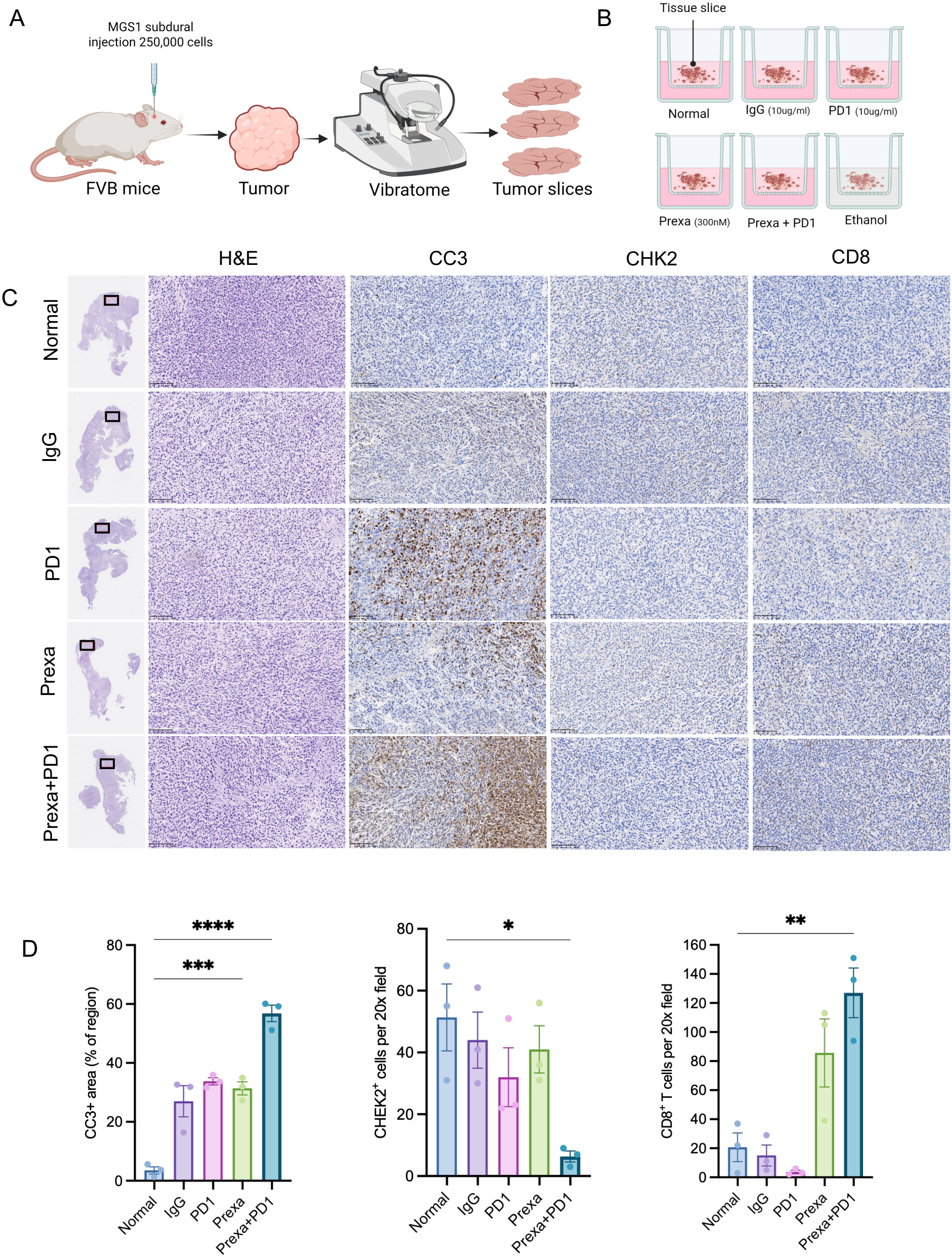
Combined prexasertib treatment and PD-1 blockade enhances apoptosis-associated responses and CD8⁺ T cell abundance in ex vivo meningioma tumor slices. **(A)** Schematic of organotypic tumor slice preparation from MGS1 meningiomas established by subdural implantation in FVB mice. (B) Schematic of ex vivo treatment conditions, including untreated control, IgG (10 μg/ml), anti-PD-1 (10 μg/ml), prexasertib (300 nM), combined prexasertib and anti-PD-1, and ethanol. (C) Representative H&E and immunohistochemical staining for cleaved caspase-3 (CC3), CHEK2, and CD8 in MGS1 tumor slices following the indicated treatments. (D) Quantification of CC3-positive staining area as a percentage of the region of interest (ROI), CHEK2⁺ cells per 20x field, and CD8⁺ T cells per 20x field. Data are presented as mean ± SEM, with individual data points representing three ROIs per treatment condition (technical replicates). Statistical significance was assessed using one-way ANOVA.

## DISCUSSION

Recurrent and high-grade meningiomas remain a major therapeutic challenge because repeated surgery and radiotherapy carry cumulative morbidity, and effective systemic therapies have not been established for most patients^2,3,5^. Although ICB has shown clinical activity in a subset of recurrent meningiomas, responses were inconsistent, emphasizing the need for biomarkers to identify tumors with pre-existing immune vulnerability and for rational combinations that convert immune-resistant tumors into immunotherapy-responsive states^10–12^. In this study, we identify *CHEK2* haploinsufficiency as a candidate biomarker of an immune inflammatory meningioma state and nominate the *CHEK2* pathway as a therapeutic vulnerability that may be exploited in combination with radiation and PD-1 blockade. By integrating genomic, bulk and single-cell transcriptomic, spatial, and functional analyses, we further demonstrate that reduced tumor-intrinsic CHEK2 expression is associated with enhanced immune-related transcriptional programs and altered tumor immune interactions. Importantly, our preclinical findings demonstrate that combining radiotherapy, checkpoint kinase inhibition, and PD-1 blockade prolongs survival and promotes a less immunosuppressive TME, highlighting a potential therapeutic strategy for aggressive meningiomas.

Our data support a model in which chromosome 22q loss, a common genomic event in meningioma, can reduce *CHEK2* dosage in addition to the well-studied NF2 gene. This finding is clinically relevant because NF2 loss and chromosome 22q alterations are among the most frequent genetic events in meningioma and are enriched in aggressive disease^6,7^. However, the biological consequences of broad 22q loss are unlikely to be limited to NF2 alone. The proximity of CHEK2 to NF2 raises the possibility that recurrent 22q loss creates combined tumor-suppressor and immune regulatory effects. The association with recurrence-free survival likely reflects broader chromosome 22q-associated genomic alterations, particularly NF2 loss, rather than an independent prognostic effect of CHEK2 deficiency. Of greater biological and therapeutic relevance, reduced CHEK2 expression was associated with immune-enriched transcriptional states. The findings suggest that CHEK2 haploinsufficiency may confer an immune vulnerability within an otherwise aggressive molecular context, potentially providing an opportunity for therapeutic intervention through ICB.

An important implication of our findings is that *CHEK2* loss may help distinguish aggressive meningiomas that are biologically immune inflamed. DNA methylation profiling has refined meningioma classification by identifying biologically distinct groups, including merlin-intact, immune-enriched, and hypermitotic tumors, that differ in outcome and therapeutic vulnerabilities beyond WHO grade alone ^8,9^. In our analyses, low *CHEK2* expression and *CHEK2* copy-number loss were associated with the immune-enriched and hypermitotic molecular classes, whereas *CHEK2*-high tumors were enriched in the merlin-intact class. Notably, CHEK2 expression was lowest in the immune-enriched methylation group, while CHEK2-high tumors exhibited enrichment of cell-cycle and proliferative pathways. Conversely, CHEK2-low tumors showed increased immune-associated transcriptional signatures, including leukocyte activation, phagocytosis, and immune-cell signaling. These data indicate that *CHEK2* expression may identify a subset of meningiomas that are immune permissive. Single-cell and spatial transcriptomic analyses further supported this interpretation. Bulk tumor profiling cannot distinguish whether immune-associated signatures arise from malignant cells, infiltrating immune cells, or their spatial organization within the TME. Single-cell and spatial transcriptomic analyses revealed that reduced tumor cell-intrinsic CHEK2 expression is associated with enhanced immune-related transcriptional states and locally enriched inflammatory niches. Notably, the inflammatory characteristics of macrophage-rich regions were associated with the neighboring CHEK2-defined malignant-cell state, suggesting that tumor-intrinsic CHEK2 may influence the local immune landscape. These observations support an emerging view that meningioma biology is shaped by the interplay between tumor-intrinsic molecular alterations and immune interactions within the TME^8,31,32^.

The heterogeneity of CHEK2 expression was further supported by protein-level analyses of human meningioma specimens. CHEK2 protein abundance varied substantially across patient-derived meningioma cells and tissues, consistent with the heterogeneity identified through genomic and transcriptomic analyses. Immunohistochemical assessment of meningioma tissue microarrays comprising 42 tumor cores confirmed substantial intertumoral variability in the percentage of CHEK2-positive tumor cells. These observations establish that CHEK2 expression is heterogeneous at the protein level in human meningiomas and provide additional clinical context for the distinct CHEK2-associated molecular states identified through genomic and transcriptomic analyses. However, whether differences in CHEK2 protein expression predicts immune responsiveness or clinical outcomes remains to be determined.

The association between *CHEK2* low states and macrophage enriched TME is particularly relevant for meningioma. TAMs are prominent components of the meningioma TME and have been implicated in malignant progression and therapeutic resistance. Prior work identified the CSF1/CSF1R axis as a potential therapeutic vulnerability in malignant meningiomas, highlighting the importance of myeloid biology in this disease^31^. Our cytokine profiling and spatial analyses suggest that *CHEK2* loss may alter tumor-cell communication with myeloid populations through changes in secreted factors and spatial immune organization. Consistent with this possibility, Chek2 deletion increased several secreted mediators associated with immune regulation and tissue remodeling, including CCL20, G-CSF, HGF, IL-27, and MMP-9, while reducing factors such as CCL5, CXCL10, IL-6, VEGF, and VCAM-1. The reduction in CCL5 and CXCL10, despite enrichment of inflammatory transcriptional programs, suggests that CHEK2 deficiency does not uniformly enhance chemokine-mediated immune recruitment. Furthermore, reduced VEGF and VCAM-1, together with increased endostatin, indicates potential changes in vascular and stromal signaling. Although some secreted factors are increased and others decreased after *Chek2* deletion, the overall pattern indicates that *CHEK2* loss remodels the meningioma secretome. The concordant regulation of selected factors, including increased CCL20 and IGFBP-3 and decreased CCL5 and LDLR, across human transcriptomic and mouse cytokine array analyses further suggests that CHEK2 depletion influences overlapping inflammatory and secretory pathways across experimental models. These findings suggest that CHEK2-dependent immune regulation involves a complex balance of inflammatory, myeloid-associated, angiogenic, and stromal signals, rather than a uniform pro-inflammatory response.

Mechanistically, our findings link *CHEK2* perturbation to inflammatory transcriptional programs, antigen-presentation markers, PD-L1 expression, extranuclear double-stranded DNA accumulation, and STING-associated signaling. *CHEK2* is a critical effector kinase downstream of ATM in the DNA double-strand break response and contributes to checkpoint activation, DNA repair signaling, and genomic stability^17,18^. Loss or inhibition of *CHEK2* may therefore increase DNA damage, cytosolic DNA accumulation, and innate immune sensing. In our models, *CHEK2* loss increased IFN-associated and antigen-presentation transcripts, including IRF7, ISG15, and MHC class I genes, while pharmacologic checkpoint kinase inhibition enhanced surface expression of MHC-I, MHC-II, and PD-L1 in human meningioma cells. Genetic Chek2 deletion also increased MHC-II and PD-L1 expression in mouse meningioma cells and was associated with increased extranuclear dsDNA signals. Consistent with the involvement of innate immune signaling, CHEK2 depletion increased STING phosphorylation in human meningioma cells. Together, these findings support a model in which CHEK2 deficiency is associated with extranuclear DNA accumulation and activation of STING-associated signaling, potentially contributing to enhanced tumor-cell immune recognition. However, the extent to which STING signaling is required for these immunological changes, as well as the contribution of cGAS and other upstream DNA-sensing mechanisms, remains to be fully established. These findings are consistent with the established connection between DNA damage, cytosolic DNA sensing, and innate immune activation and provide a mechanistic basis for linking *CHEK2* haploinsufficiency to immune activation in this disease.

Several limitations should be considered. *CHEK2* loss occurs in the broader chromosome 22q/NF2 loss context, making it difficult to fully separate the effects of *CHEK2* haploinsufficiency from NF2 deficiency and other co-deleted genes. Although genetic and pharmacologic perturbation studies support a functional role for *CHEK2*, future rescue experiments restoring CHK2 in *CHEK2*-deficient models will be important to establish causality. Second, prexasertib targets both CHK1 and CHK2. Therefore, therapeutic effects observed with prexasertib may reflect combined checkpoint kinase inhibition rather than CHEK2-specific inhibition. Selective genetic models, rescue experiments, and more selective inhibitors will be needed to define the relative contributions of CHK1 and CHK2. Third, patient-derived tissues and primary cultures are inherently heterogeneous, and larger cohorts will be required to validate CHEK2 status as a predictive biomarker for ICB. Although CHEK2 protein expression was heterogeneous across patient specimens, the current tissue-level analyses do not establish a direct relationship between CHEK2 abundance and immune-cell infiltration or therapeutic response. The single-cell analyses relied on inferred CHEK2 expression, and the spatial transcriptomic analyses identify associations rather than direct interactions between tumor cells and immune populations. Fourth, although increased STING phosphorylation following CHEK2 depletion supports an association with innate immune signaling, the requirement for STING and the contribution of other nucleic acid-sensing pathways remain to be established. Additional mechanisms may contribute, including DNA damage response alterations, type I interferon signaling, cytokine secretion, and macrophage remodeling. Finally, the therapeutic studies were conducted primarily in preclinical models, and further investigation is required to determine the efficacy, tolerability, and optimal treatment sequence of radiation, checkpoint kinase inhibition, and PD-1 blockade in patients with aggressive meningiomas.

In summary, this study identifies a previously unrecognized subgroup of meningiomas characterized by CHEK2 deficiency and an immune-enriched TME that may be more permissive to ICB. Our findings demonstrate that CHEK2 deficiency activates anti-tumor immune pathways, supporting CHEK2 status as a potential biomarker for immunotherapy stratification. These results provide a foundation for developing precision immunotherapy strategies for aggressive meningiomas that are refractory to surgery or radiation. Importantly, patients with CHEK2-intact tumors, which may lack an intrinsically inflamed TME, could potentially benefit from a combination of radiation, CHEK2 inhibition, and PD-1 blockade, thereby broadening therapeutic options. Furthermore, our organotypic brain tumor slice culture platform could enable functional assessment of treatment responses to inform patient selection for future clinical trials.

## MATERIALS AND METHODS

### Study approval

All animal procedures were approved by the Institutional Animal Care and Use Committee (IACUC) of Northwestern University (IS00028126). Human meningioma specimens and associated clinical and molecular data from the Northwestern institutional cohort were obtained under an Institutional Review Board (IRB)-approved protocol (STU00223634). External meningioma cohort data from the University of California, San Francisco (UCSF) and Baylor College of Medicine were obtained from previously published studies conducted under their respective institutional IRB-approved protocols, as previously described ^33,34^.

### Mouse models and animal husbandry

Immunocompetent FVB/N mice were used to establish syngeneic orthotopic meningioma models through intracranial implantation of murine MGS1 cells. Mice were maintained under specific pathogen-free conditions with unrestricted access to food and water. All animal procedures were conducted in accordance with protocols approved by the Institutional Animal Care and Use Committee (IACUC) at Northwestern University (IS00028126). Animals were monitored for body weight, neurological abnormalities, and signs of tumor progression and euthanized upon reaching predefined humane endpoints. Experimental cohorts consisted of 6-week-old mice, with equal representation of males and females in each group.

### Cell lines and culture conditions

Human meningioma cell lines IOMM-Lee (ATCC CRL-3370) and CH157-MN, murine MGS1 meningioma cells, and human U87 glioblastoma cells were used in this study. Patient-derived primary meningioma cells were obtained from the Northwestern Nervous System Tumor Bank (NSTB). IOMM-Lee and CH157-MN cells were cultured in Dulbecco’s Modified Eagle Medium/Nutrient Mixture F-12 (DMEM/F-12; Gibco) supplemented with 10% fetal bovine serum (FBS) and sodium pyruvate, as previously described^35^. MGS1 cells were maintained in DMEM supplemented with 10% FBS, 1% penicillin–streptomycin, following established culture conditions^35^. U87 (ATCC HTB-14) cells were maintained DMEM supplemented with 10% FBS, 1% penicillin–streptomycin. All cells were cultured at 37°C in a humidified atmosphere containing 5% CO₂ and routinely screened for mycoplasma contamination. All established cell lines were authenticated by short tandem repeat profiling and routinely tested for mycoplasma contamination.

### Generation of CHEK2 knockout cell lines

Plasmid constructs containing guide RNAs targeting the non-targeting control (NTC), human CHEK2, and mouse Chek2 have been described in our previous study^36^. For human CHEK2 knockout, the CHEK2 C3.2 guide RNA plasmid (Addgene #90628; gift from Iain Cheeseman) was introduced into Cas9-expressing blasticidin resistant IOMM-Lee and CH157-MN cells. Non-targeting control (NTC) cells were selected with blasticidin (5 µg/ml), whereas CHEK2 knockout cells were selected with blasticidin (5 µg/ml) and puromycin (1 µg/ml). Mouse Chek2 knockout and control constructs were used to generate Chek2 knockout and NTC MGS1 cells, both selected with puromycin (1 µg/ml). Following antibiotic selection, cells were expanded, and CHEK2 protein depletion was confirmed by immunoblotting.

### Intracranial subdural tumor implantation

Orthotopic meningioma models were established by implanting murine MGS1 cells into the subdural compartment of immunocompetent FVB/N mice, adapting a previously established syngeneic meningioma model^35^. Mice were anesthetized and positioned in a stereotaxic apparatus. A small cranial opening was created, and 2.5 × 10⁵ MGS1 cells suspended in 2.5 µL of sterile phosphate-buffered saline were injected into the subdural space. Following implantation, animals received postoperative care and were routinely monitored for neurological symptoms and tumor progression.

### Immunoblotting

Meningioma cells were lysed in radioimmunoprecipitation assay buffer, RIPA, Thermo Fisher Scientific, # 89900, supplemented with protease inhibitors, # 78429. Total protein concentrations were determined using a bicinchoninic acid assay, Thermo Fisher Scientific, # PI23225. Equal amounts of protein were separated by SDS-PAGE and transferred onto nitrocellulose membranes, Bio-Rad, catalog no. 1620112. Membranes were incubated overnight at 4°C with primary antibodies against CHEK2, #2662; phosphorylated CHEK2 Thr68, #2197; phosphorylated TBK1 Ser172, #5483; phosphorylated IRF3 Ser396, #29047; phosphorylated STING Ser366 for human cells, #50907; phosphorylated STING Ser365 for mouse cells, #72971; and β-ACTIN, #4970, all from Cell Signaling Technology. Following incubation with appropriate secondary antibodies, immunoreactive bands were visualized using a Bio-Rad ChemiDoc imaging system, with β-ACTIN serving as the loading control.

### Membrane-based cytokine array assay

Conditioned media from non-targeting control (NTC) and Chek2 knockout MGS1 meningioma cells were collected after 48 hours and analyzed using the Mouse XL Cytokine Array Kit, R&D Systems, Bio-Techne, # ARY028, according to the manufacturer’s instructions. Supernatants were centrifuged to remove cellular debris and incubated overnight at 4°C with antibody-coated membranes. Following incubation with detection antibodies and streptavidin-HRP, chemiluminescent signals were visualized and quantified using ImageJ. Duplicate spots were averaged, background-subtracted, and compared between NTC and Chek2 knockout samples to determine relative changes in secreted factors.

### Radiotherapy and pharmacological treatment

FVB/N mice bearing intracranial MGS1 meningiomas were randomized into treatment groups on day 7 after tumor implantation. Mice received anti–PD-1 antibody or isotype control (200 µg/mouse, intraperitoneally), prexasertib, fractionated radiotherapy (2 Gy per fraction), or the indicated combinations according to the experimental schedules. Treatment groups included radiotherapy alone, radiotherapy plus anti-PD-1, radiotherapy plus prexasertib, and triple-combination therapy. A separate cohort received prexasertib and anti-PD-1 with or without radiotherapy. Mice were monitored until predefined humane endpoints, and survival was assessed using Kaplan-Meier analysis with the log-rank test.

### Immunofluorescence staining and quantification of cytosolic dsDNA

NTC and *Chek2* KO MGS1 meningioma cells were cultured on coverslips, fixed with 4% paraformaldehyde, washed with PBS, permeabilized using a detergent-based buffer, and blocked with BSA-containing blocking buffer. Cells were incubated overnight at 4°C with mouse anti-dsDNA primary antibody (Abcam, catalog no. ab27156; 1:100), followed by goat anti-mouse IgG Alexa Fluor 594 secondary antibody (Abcam, catalog no. ab150120; 1:500) for 1 h at room temperature in the dark. Nuclei were counterstained with DAPI, and coverslips were mounted using antifade mounting medium. Fluorescence images were acquired at 40× magnification using a Nikon Ti2 widefield fluorescence microscope with identical acquisition settings across experimental groups. Cytosolic dsDNA accumulation was quantified using ImageJ/Fiji by measuring dsDNA fluorescence outside DAPI-positive nuclear regions. For each image, four regions of interest (ROIs) were selected outside the DAPI-positive nuclear regions, and the mean dsDNA fluorescence intensity was measured within each ROI^37^. The fluorescence intensity values from the four ROIs were averaged to obtain a single mean intensity value per image. The mean fluorescence intensity values obtained from the images were subsequently averaged to generate one quantitative value per technical replicate.

### Histopathological assessment and immunohistochemistry

Tumor tissues were collected, fixed in 10% PFA, paraffin-embedded, and sectioned at 5 µm thickness. Sections were stained with hematoxylin and eosin (H&E) for histopathological evaluation. Immunohistochemistry was performed using antibodies against FOXP3, CD206, and CD8 to assess immune-cell populations within the TME. Following deparaffinization and antigen retrieval, sections were incubated with primary antibodies and appropriate horseradish peroxidase conjugated detection reagents. Immunoreactivity was visualized using 3,3′-diaminobenzidine (DAB), followed by hematoxylin counterstaining. Stained sections were imaged at 20× magnification and analyzed using QuPath software. Three nonoverlapping tumor regions per specimen were selected for quantitative analysis, excluding areas of necrosis, tissue folds, and staining artifacts. FOXP3-positive and CD8-positive cells were quantified as the number of positive cells per 20× field, using nuclear detection and DAB intensity-based classification for FOXP3 and cell detection with DAB positivity assessment for CD8. CD206 staining was quantified as the percentage of DAB-positive area within the analyzed tumor region, calculated as the DAB-positive area divided by the total analyzed tumor area. Measurements from the three fields were averaged to obtain a single tumor-level value for statistical analysis, with each tumor considered an independent biological replicate.

### Single nucleus RNA-sequencing processing and analysis

snRNA-seq data was retrieved from a publicly available source (https://doi.org/10.1038/s41588-025-02475-w). Cells with fewer than 400 genes and genes expressed in fewer than 3 cells were excluded from analysis. The data was normalized according to library size and log transformed. The top 3000 highly variable genes together with CHEK2 were selected for analysis. Sample integration was performed using scVI tools, with sample label as batch covariate. Cell types were annotated using marker-gene module scores (Supplementary Table 1). Tumor cells were identified using copy number profiles and literature cell annotation. CHEK2 expression was estimated using scVI-denoised normalized expression (get_normalized_expression). Tumour cells were subdivided into tertiles based on CHEK2 expression and the upper and lower tertile were used for differential gene expression (DE) analysis. Pseudobulk transcriptional programs were compiled from samples with at least 10 cells per group. Counts were summed per sample and nucleus subgroup. The data were normalized using the DESeq2 package (10.1186/s13059-014-0550-8). A Wald test was performed and adjusted for false discovery rate (FDR). A pre-ranked GSEA (gseapy) was performed on the DE results using MSigDB Hallmark 2020 gene sets.

### Spatial transcriptomics data processing and analysis

Spot-based 10x Visium spatial transcriptomics samples were retrieved from in-house and published databases (https://doi.org/10.1038/s41588-025-02475-w; Supplementary table 2). Cell type abundances per spot were estimated using cell2location using the snRNA-seq data as reference (https://doi.org/10.1038/s41587-021-01139-4). Each Visium sample was assessed separately on the genes shared with the reference using 30.000 training epochs and 100 posterior samples. Posterior mean abundance was used for all downstream analysis. Spots with an estimated tumor cell fraction of > 0.5 were assigned as tumor spots. Sample tumor purity was assessed as the mean spot tumor fraction. Spatial co-localization of TAMs or T cells with CHEK2-high and CHEK2-low/mid malignant cells (mean of the low and mid abundances) was quantified within tumor spots using bivariate Moran’s I (esda Moran_BV) with a row-standardized 6-nearest-neighbour weight matrix (libpysal).

To assess whether local transcriptional signatures of CHEK2-high/low tumor cells and TAMs were related, we defined four spot groups within individual Visium samples: CHEK2-high/TAM-high, CHEK2-high/TAM-low, CHEK2-low/TAM-high, and CHEK2-low/TAM-low. TAM quantity and CHEK2-high or low predominance was matched between spot groups within individual samples to allow for balanced comparisons. A Visium sample would only be included in the analysis if it contained at least 15 spots of each spot group. Pseudobulk profiles of the four spot groups from individual samples were used for PCA and DE analysis; DESeq2 was used to normalize and variance-stabilize gene expression and removeBatchEffect method to remove batch effects was used from the Limma package. PCA was plotted using the 2000 most variable genes. A DESeq2 model was used for DE testing, correcting for the tumor section and the cohort. Four Wald contrasts were evaluated: TAM-high vs − low within each CHEK2 stratum, and CHEK2-high vs − low within each TAM stratum. Each gene’s CHEK2 and TAM effects were taken as the mean log2 fold change of the matching pair of contrasts. Genes with adjusted P < 0.05 in at least one contrast were assigned to the quadrant given by the signs of those two effects. Genes with the smallest FDR adjusted p values were selected for plotting. A pre-ranked GSEA aanlysis for MSigDB Hallmark 2020 gene sets was used.

### RNA sequencing and transcriptomic analysis

Total RNA was extracted from CH157-MN CHEK2 knockout and non-targeting control (NTC) cells using a Zymo Research RNA extraction kit, with three biological replicates per condition. RNA samples were submitted to Novogene for library preparation using poly(A) enrichment and sequenced on an Illumina platform with 150-bp paired-end reads. Differential gene expression analysis and gene set enrichment analysis (GSEA) were performed to identify transcriptional changes and signaling pathways associated with CHEK2 depletion.

### Statistical analyses

Flow cytometry data were analyzed using FlowJo v10.10, and statistical analyses were performed using GraphPad Prism v10.4.0. Two-group comparisons were performed using two-tailed Student’s t tests, whereas multiple-group comparisons used one-way or two-way ANOVA with appropriate post hoc tests. Correlations were assessed using Pearson or Spearman analyses, as appropriate. Survival was evaluated using Kaplan-Meier analysis and the log-rank test. All tests were two-sided, with P < 0.05 considered statistically significant.

## Funding

This work was supported by R01NS138769 to CD, Developmental Research Program (DRP) subaward to CD from the NIH/NCI P50CA221747 SPORE for Translational Approaches to Brain Cancer (PI: Dr. Maciej Lesniak) and 1R01CA245969 to AMS.

## Acknowledgements

We thank the Mouse Histology & Phenotyping Laboratory, Pathology Core Facility, Flow Cytometry Core Facility, and Northwestern Nervous System Tumor Bank (NSTB) at Northwestern University for their technical assistance and support. These core facilities are supported in part by the National Cancer Institute grants P30 CA060553 and P50 CA221747. We are deeply grateful to the patients and their families for providing informed consent for the use of patient tissue in this research.

## Conflict of Interest Statement

All the authors declare that they have no potential conflicts of interest.

## Author Contributions

H.A., M.W.Y., and C.D. conceived and designed the study; H.A. and C.D. developed the methodology; H.A., L.v.H., N.Z., H.T.S.C., S.T., A.M., J.Z., M.C., L.C., V.K., M.G., K.M., A.S., T.K.S., R.J., O.K., and K.S.D. contributed to investigation and data analysis; H.A. and N.Z. performed the animal experiments; P.J. and C.H. contributed to neuropathological evaluation; L.v.H. and D.H.H. contributed to bioinformatics and transcriptomic analyses; A.J.P., D.R.R., A.M.S., A.B.H., and S.T.M. provided scientific expertise and resources; H.A. curated the data and prepared the original manuscript draft; M.W.Y. and C.D. supervised the study; C.D. contributed to funding acquisition; all authors reviewed and edited the manuscript and approved the final version.

## Animal Ethics Approval

All animal experiments were approved by the Northwestern University IACUC (Protocol #IS00028126). For studies using animals, the methods used were in accordance with standards set by the institutional animal care and use committee.

## Data availability

Bulk RNA-sequencing data from CHEK2-knockout and control CH157-MN meningioma cells have been deposited in GEO (GSE354363) and will be publicly released upon publication. Other sequencing data are available from the corresponding author upon reasonable request, subject to ethical approval and data access agreements. TCGA and GTEx expression data were obtained from the UCSC Xena TOIL hub, and TCGA copy-number data were accessed through cBioPortal. Mass spectrometry based immunopeptidomics data have been deposited with the ProteomeXchange Consortium through PRIDE under accession number PXD086291.

---

**Supplementary Figure 1.**
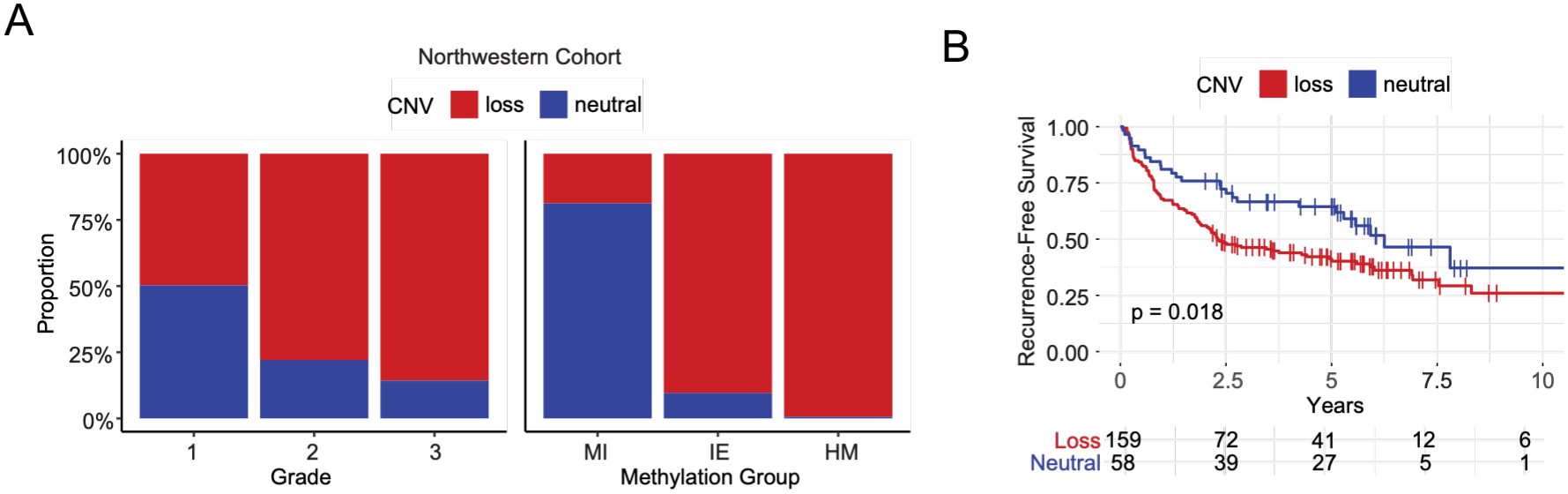
CHEK2 copy-number loss is associated with higher tumor grade, molecular subtypes, and shorter recurrence-free survival in the Northwestern meningioma cohort. **(A)** Distribution of CHEK2 copy-number loss and copy-number-neutral status across WHO grades (1-3) and DNA methylation groups (Merlin-intact, immune-enriched, and hypermitotic) in the Northwestern cohort. (B) Kaplan-Meier analysis of recurrence-free survival stratified by CHEK2 copy-number status in the Northwestern cohort (P = 0.018). Numbers at risk are shown below the survival curves. CNV, copy-number variation; MI, Merlin-intact; IE, immune-enriched; HM, hypermitotic.

**Supplementary Figure 2.**
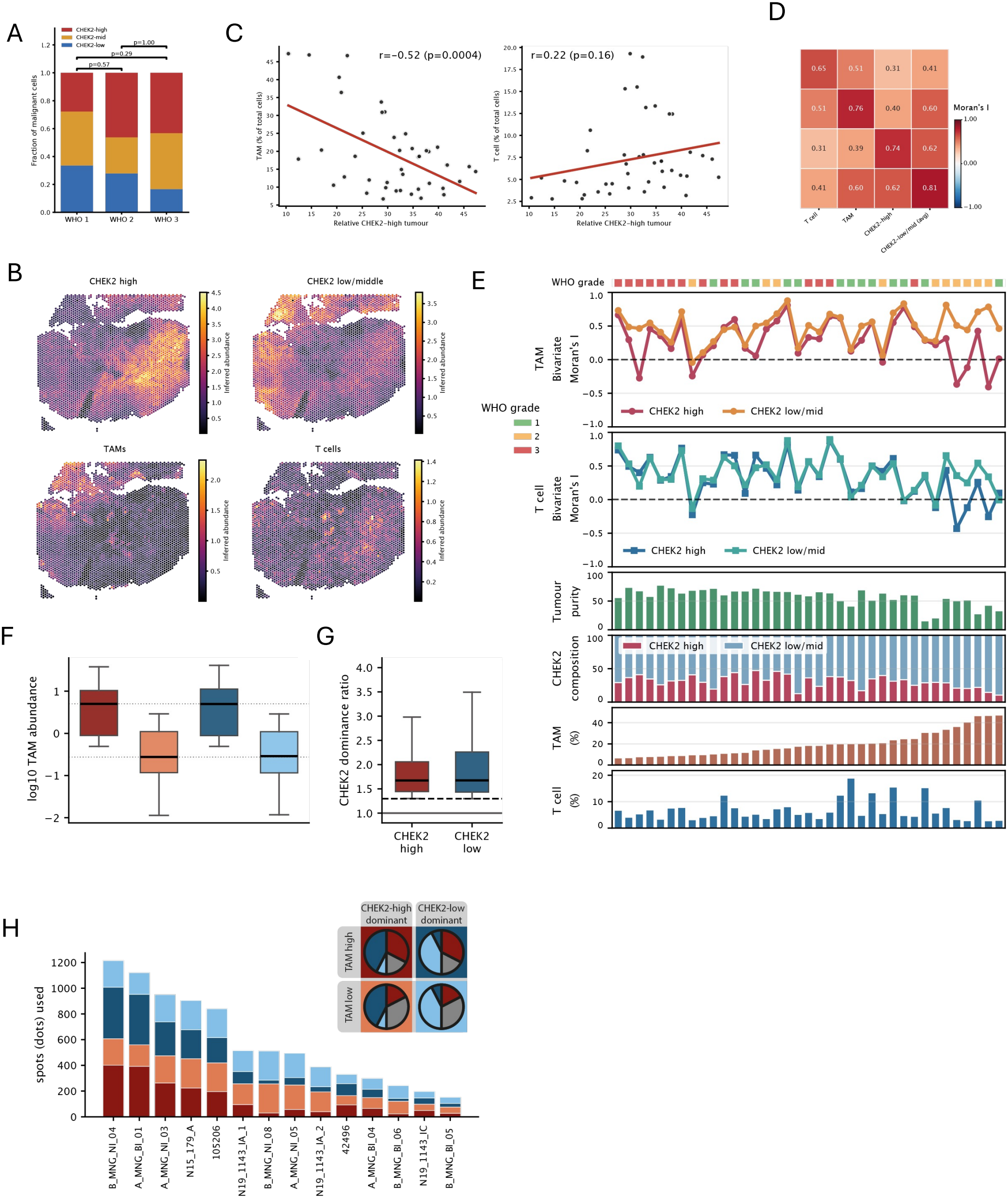
Additional single-nucleus and spatial analyses supporting CHEK2-defined malignant-cell states and immune-context relationships. (**A**) Distribution of CHEK2-high, CHEK2-mid, and CHEK2-low malignant-cell fractions across WHO grades. (**B**) Representative Visium spatial maps showing inferred abundance of CHEK2-high malignant cells, CHEK2-low/mid malignant cells, TAMs, and T cells within the same tumor section. (**C**) Correlation between relative CHEK2-high malignant-cell abundance and TAM or T cell abundance across Visium samples. (**D**) Heatmap showing bivariate Moran’s I spatial association scores among T cells, TAMs, CHEK2-high malignant cells, and CHEK2-low/mid malignant cells. (**E**) Sample-level summary of bivariate Moran’s I scores for spatial associations between CHEK2-defined malignant-cell states and TAMs or T cells as a function of WHO grade, tumor purity, CHEK2 composition, and inferred TAM and T cell abundance across samples. (**F**) Box plots showing TAM abundance in sample-matched CHEK2/TAM-defined Visium spot groups, illustrating similar TAM abundance between the TAM-high and TAM-low Visium spot groups. (**G**) Box plots showing CHEK2 dominance ratios across CHEK2/TAM-defined Visium spot groups, illustrating similar dominance of CHEK2-high and CHEK2-low fractions in the respective Visium spot groups. (**H**) Number of Visium spots assigned to each CHEK2/TAM-defined spatial group across individual meningioma samples (sample IDs indicated on the x-axis). The inset defines the four spatial categories based on CHEK2 dominance and TAM abundance. Abbreviations: TAM, tumor-associated macrophage; UMAP, uniform manifold approximation and projection; GSEA, gene set enrichment analysis; NES, normalized enrichment score; PC, principal component; WHO, World Health Organization.

**Supplementary Figure 3.**
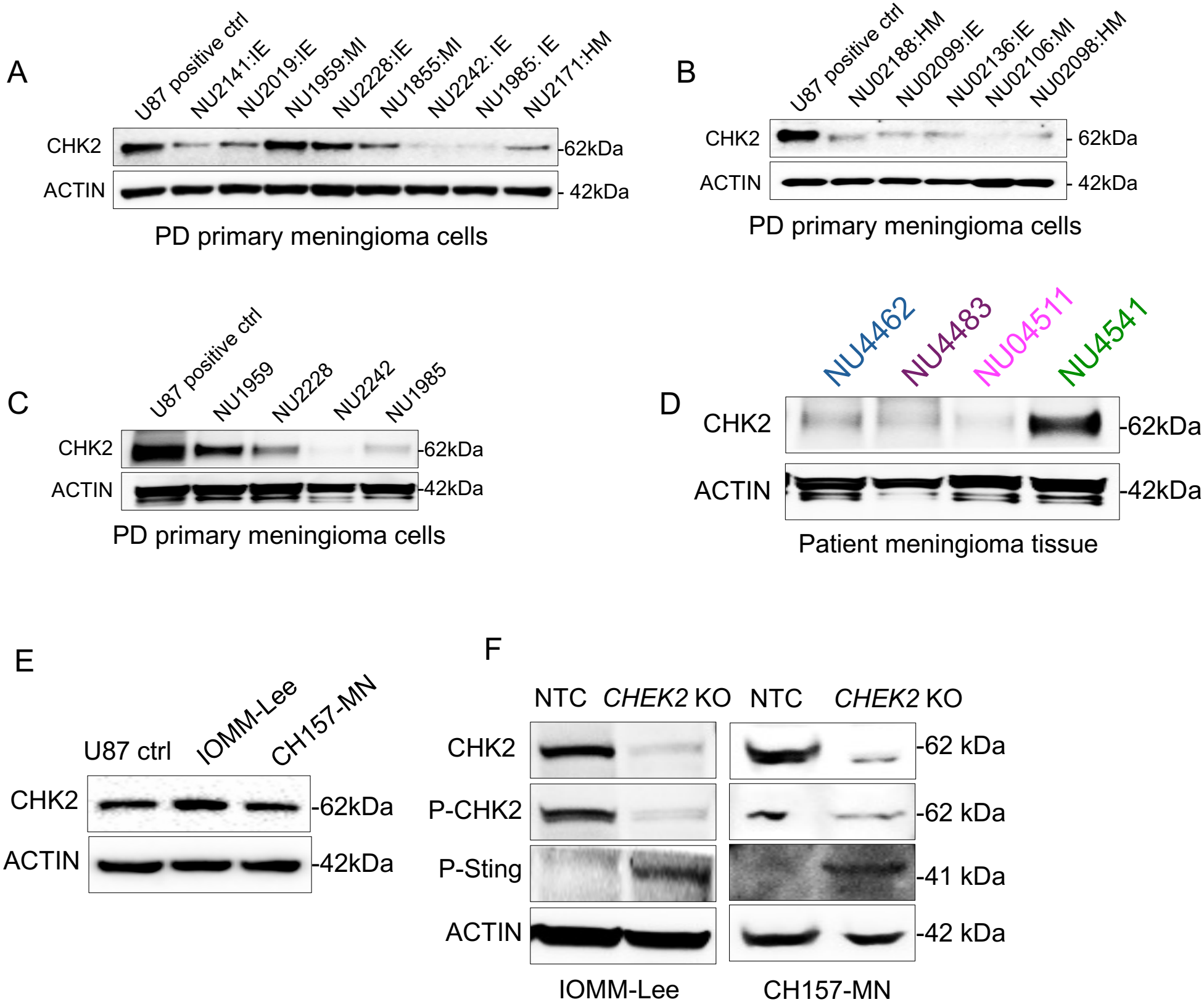
CHEK2 protein expression and STING phosphorylation in human meningioma cells and tissues. (**A and B**) Immunoblot analysis of CHEK2 expression in patient-derived primary meningioma cells across DNA methylation groups, with U87 glioblastoma cells included as a positive control. IE, immune-enriched; MI, Merlin-intact; HM, hypermitotic. (**C**) Immunoblot analysis of CHEK2 expression in selected patient-derived primary meningioma cells. (**D**) Immunoblot analysis of CHEK2 expression in human meningioma tissue specimens. (**E**) Immunoblot analysis of CHEK2 expression in human IOMM-Lee and CH157-MN meningioma cell lines, with U87 cells included as a positive control. (**F**) Immunoblot analysis of total CHEK2, phosphorylated CHEK2 (p-CHEK2), and phosphorylated STING (p-STING) in non-targeting control (NTC) and *CHEK2* KO IOMM-Lee and CH157-MN cells.

**Supplementary Figure 4.**
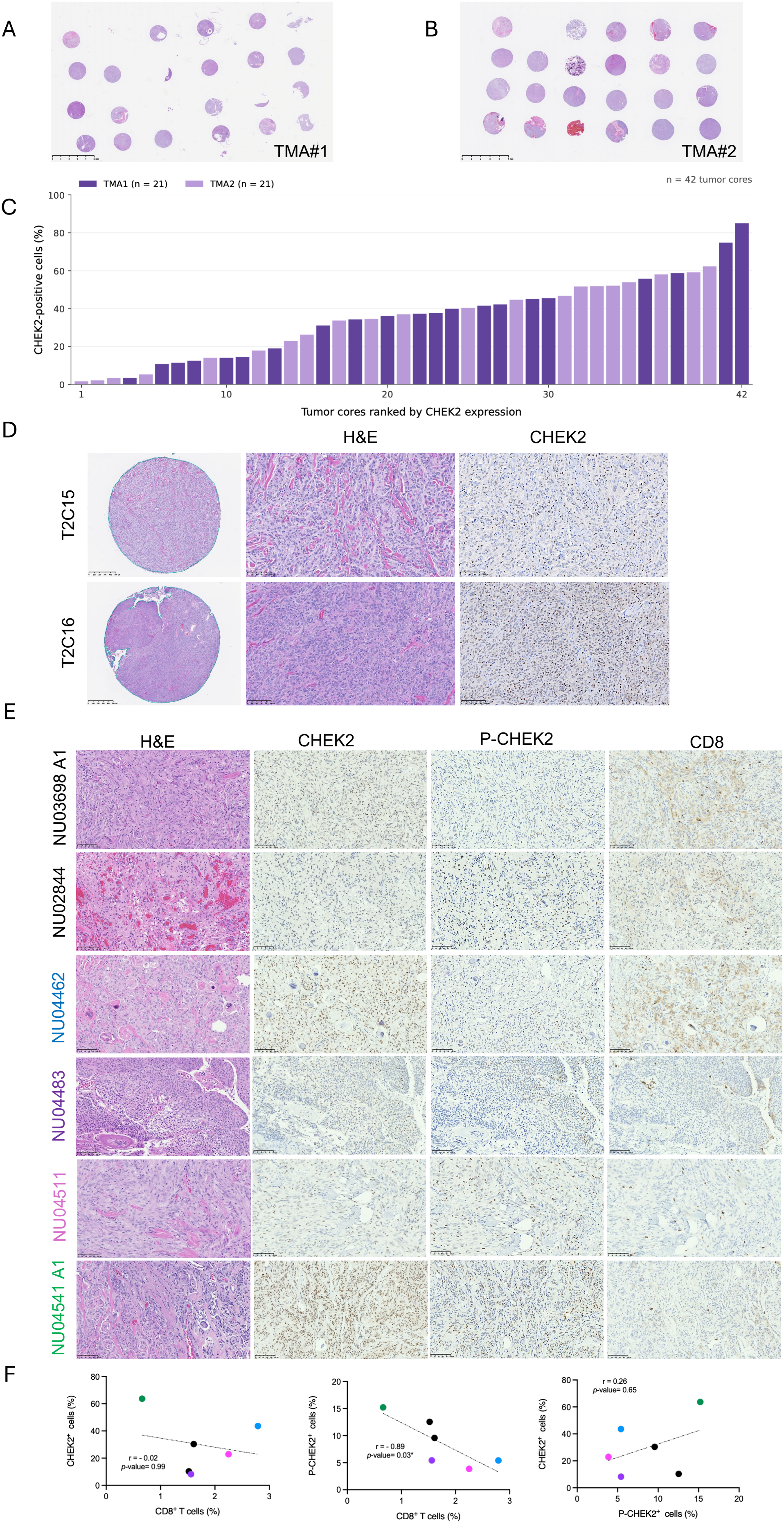
Heterogeneous CHEK2 protein expression in human meningioma specimens. (**A and B**) Representative H&E-stained images of two meningioma tissue microarrays (TMAs), each containing 21 tumor cores. (**C**) Quantification of CHEK2-positive cells across 42 meningioma tumor cores, ranked by the percentage of CHEK2-positive cells. (**D**) Representative H&E and CHEK2 immunohistochemical staining of meningioma TMA cores. (**E**) Representative H&E and immunohistochemical staining for CHEK2, phosphorylated CHEK2 (p-CHEK2), and CD8 in human meningioma specimens. (**F**) Correlation analyses between CHEK2 and CD8⁺ T cell abundance, p-CHEK2 and CD8⁺ T cell abundance, and CHEK2 and p-CHEK2 expression (*n* = 6). Correlations were assessed using Spearman’s rank correlation test. Correlation coefficients (*r*) and *P* values are indicated in the graphs.

**Supplementary Figure 5.**
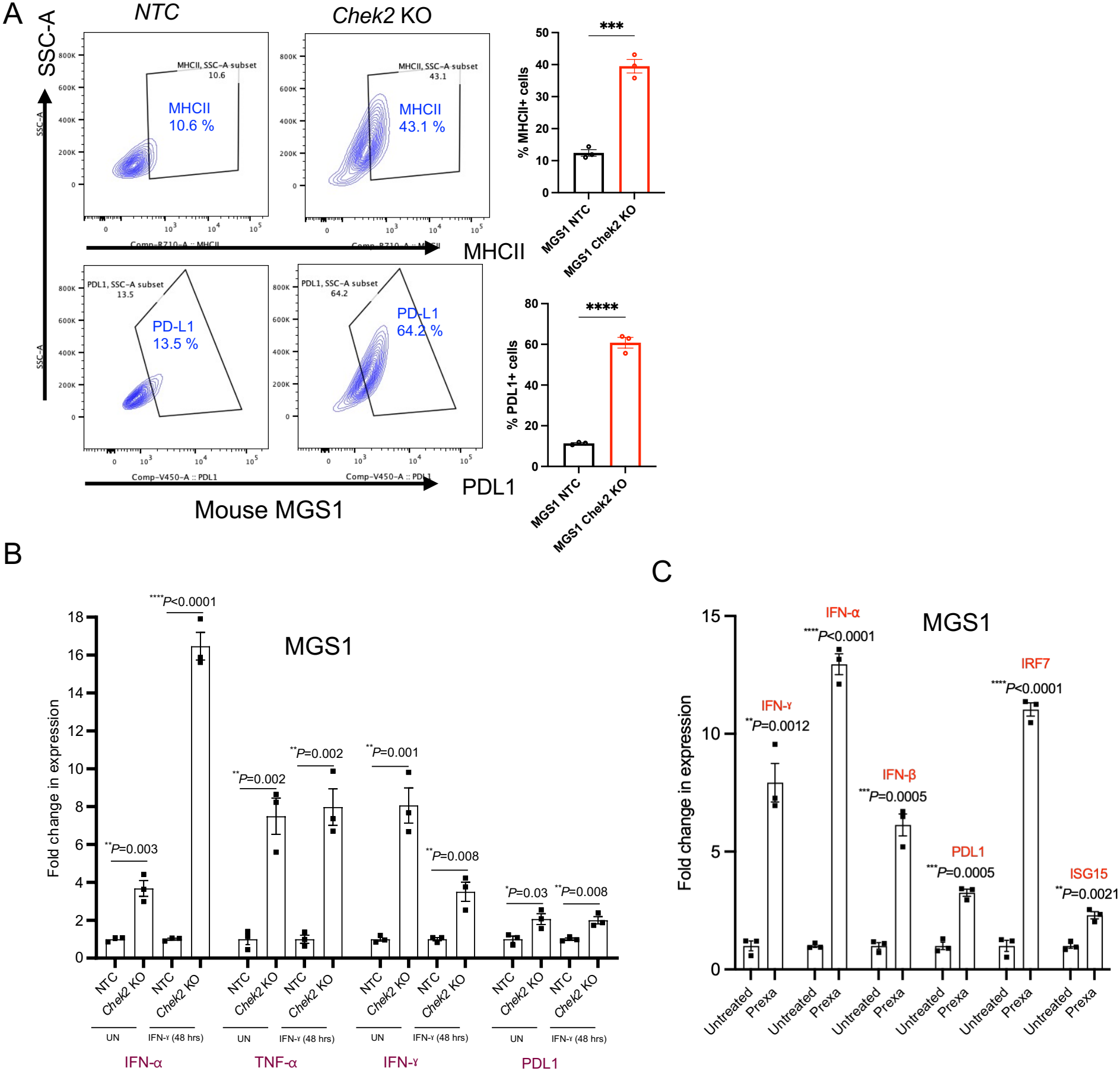
Genetic and pharmacological targeting of CHEK2 modulates immune-marker expression and inflammatory signaling in mouse meningioma cells. **(A)** Representative flow cytometry plots and quantification of MHC-II and PD-L1 expression in MGS1 NTC and *Chek2* KO cells. (B) RT-qPCR analysis of *Ifna*, *Tnf*, *Ifng*, and *Cd274* expression in MGS1 NTC and *Chek2* KO cells under untreated conditions or following IFN-γ stimulation for 48 hours. (**C**) RT-qPCR analysis of *Ifng*, *Ifna*, *Ifnb*, *Cd274*, *Irf7*, and *Isg15* expression in MGS1 cells treated with or without prexasertib. Data are presented as mean ± SEM. Statistical significance was determined using unpaired two-tailed *t* tests (A) and multiple unpaired *t* tests (B and C). *P* values are indicated in the graphs.

**Supplementary Figure 6.**
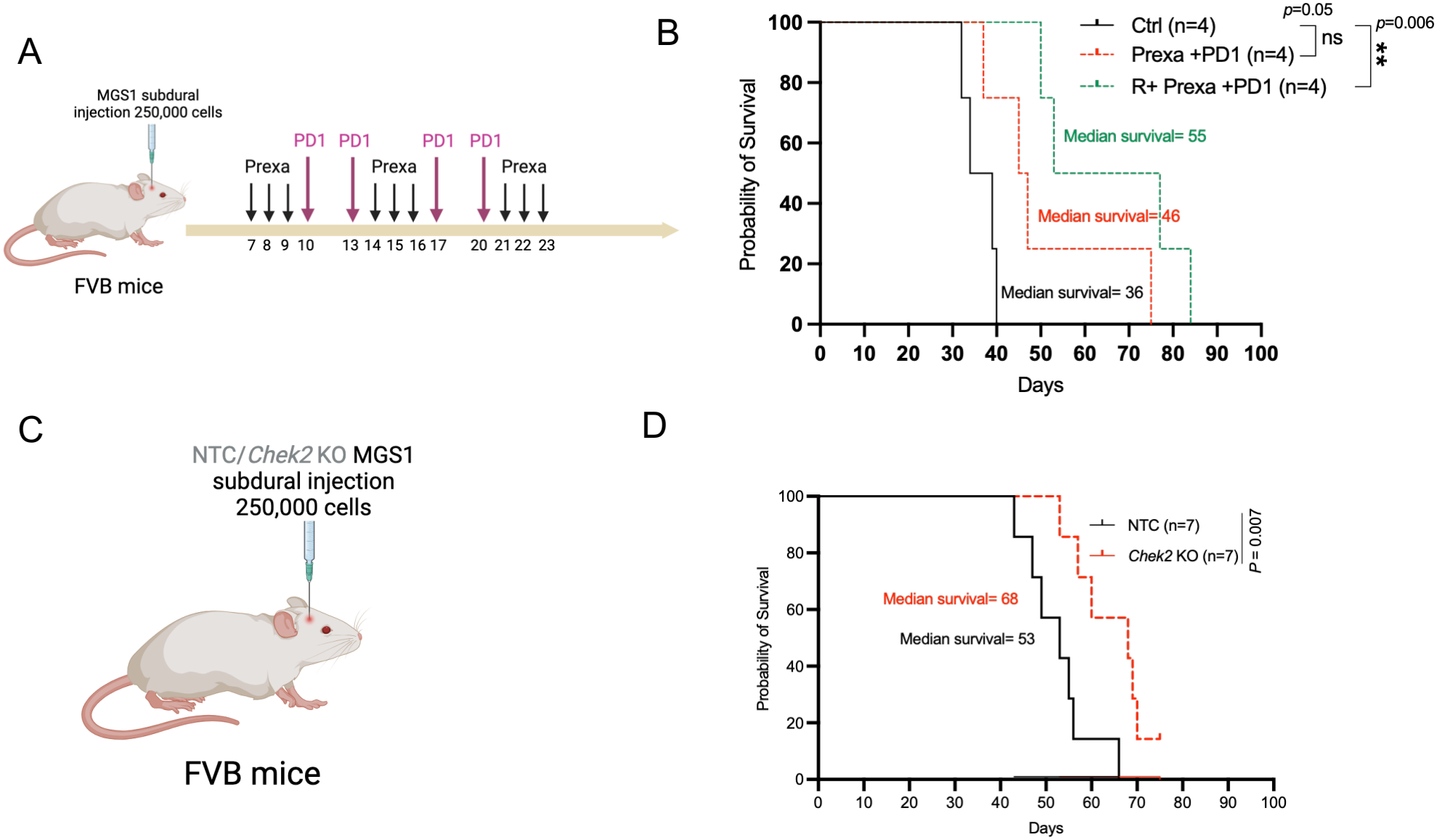
Therapeutic evaluation of CHEK2 inhibition and PD-1 blockade in meningioma models. (**A**) Schematic of the treatment schedule in FVB mice bearing orthotopic MGS1 meningiomas, showing the prexasertib and anti–PD-1 schedule. (**B**) Kaplan–Meier survival analysis of mice treated with control, prexasertib plus anti–PD-1, or radiation plus prexasertib and anti PD-1. Median survival was 36, 46, and 55 days, respectively. (**C**) Schematic of orthotopic implantation of MGS1 non-targeting control (NTC) or *Chek2* knockout (KO) cells in FVB mice. (**D**) Kaplan-Meier survival analysis of mice bearing NTC or *Chek2* KO tumors (median survival, 53 and 68 days, respectively).

## Notes

### Competing Interest Statement

The authors have declared no competing interest.

## REFERENCES AND NOTES

1 Price, M., et al. CBTRUS statistical report: primary brain and other central nervous system tumors diagnosed in the United States in 2018–2022. Neuro-oncology 27, iv1–iv66 (2025).

2 Ostrom, Q. T., et al. CBTRUS statistical report: primary brain and other central nervous system tumors diagnosed in the United States in 2013–2017. Neuro-oncology 22, iv1–iv96 (2020).

3 Buerki, R. A., et al. An overview of meningiomas. Future oncology 14, 2161–2177 (2018).

4 Goldbrunner, R., et al. EANO guideline on the diagnosis and management of meningiomas. Neuro-oncology 23, 1821–1834 (2021).

5 Caccese, M., et al. The role of radiation therapy and systemic treatments in meningioma: The present and the future. Cancer Medicine 12, 16041–16053 (2023).

6 Ruttledge, M. H., et al. Evidence for the complete inactivation of the NF2 gene in the majority of sporadic meningiomas. Nature genetics 6, 180–184 (1994).

7 Bi, W. L., et al. Genomic landscape of high-grade meningiomas. NPJ genomic medicine 2, 15 (2017).

8 Choudhury, A., et al. Meningioma DNA methylation groups identify biological drivers and therapeutic vulnerabilities. Nature genetics 54, 649–659 (2022).

9 Nassiri, F., et al. A clinically applicable integrative molecular classification of meningiomas. Nature 597, 119–125 (2021).

10 Chen, W. C., et al. Targeted gene expression profiling predicts meningioma outcomes and radiotherapy responses. Nature medicine 29, 3067–3076 (2023).

11 Bi, W. L., et al. Activity of PD-1 blockade with nivolumab among patients with recurrent atypical/anaplastic meningioma: phase II trial results. Neuro-oncology 24, 101–113 (2022).

12 Brastianos, P. K., et al. Phase 2 study of pembrolizumab in patients with recurrent and residual high-grade meningiomas. Nature communications 13, 1325 (2022).

13 Nidamanuri, P. & Drappatz, J. Immune checkpoint inhibitor therapy for recurrent meningiomas: a retrospective chart review. Journal of Neuro-Oncology 157, 271–276 (2022).

14 Landry, A. P., et al. Spatially resolved single-cell analyses of human meningioma identify novel cell states influencing tumor microenvironment and progression. Nature Genetics 58, 1383–1395 (2026).

15 Lucas, C.-H. G., et al. Spatial genomic, biochemical and cellular mechanisms underlying meningioma heterogeneity and evolution. Nature genetics 56, 1121–1133 (2024).

16 Wang, A. Z., et al. Single-cell profiling of human dura and meningioma reveals cellular meningeal landscape and insights into meningioma immune response. Genome medicine 14, 49 (2022).

17 Zannini, L., Delia, D. & Buscemi, G. CHK2 kinase in the DNA damage response and beyond. Journal of molecular cell biology 6, 442–457 (2014).

18 Squatrito, M., et al. Loss of ATM/Chk2/p53 pathway components accelerates tumor development and contributes to radiation resistance in gliomas. Cancer cell 18, 619–629 (2010).

19 Jekimovs, C., et al. Low frequency of CHEK2 1100delC allele in Australian multiple-case breast cancer families: functional analysis in heterozygous individuals. British Journal of Cancer 92, 784–790 (2005).

20 Sodha, N., Mantoni, T. S., Tavtigian, S. V., Eeles, R. & Garrett, M. D. Rare germ line CHEK2 variants identified in breast cancer families encode proteins that show impaired activation. Cancer research 66, 8966–8970 (2006).

21 Wang, L., et al. Inhibition of the ATM/Chk2 axis promotes cGAS/STING signaling in ARID1A-deficient tumors. The Journal of clinical investigation 130, 5951–5966 (2020).

22 Mackenzie, K. J., et al. cGAS surveillance of micronuclei links genome instability to innate immunity. Nature 548, 461–465 (2017).

23 Harding, S. M., et al. Mitotic progression following DNA damage enables pattern recognition within micronuclei. Nature 548, 466–470 (2017).

24 Dmello, C., et al. Checkpoint kinase 1/2 inhibition potentiates anti-tumoral immune response and sensitizes gliomas to immune checkpoint blockade. Nature communications 14, 1566 (2023).

25 Buscemi, G., et al. DNA damage-induced cell cycle regulation and function of novel Chk2 phosphoresidues. Mol Cell Biol 26, 7832–7845 (2006). 10.1128/mcb.00534-06

26 Lee, G. & Shih, H. A. The Role of Radiotherapy in the Treatment of Higher-Grade Meningioma. Neurosurg Clin N Am 34, 463–478 (2023). 10.1016/j.nec.2023.02.013

27 Maas, S. L., et al. A microenvironment-determined risk continuum refines subtyping in meningioma and reveals determinants of machine learning-based tumor classification. Nature Genetics, 1–14 (2026).

28 Matsuoka, S., et al. Ataxia telangiectasia-mutated phosphorylates Chk2 in vivo and in vitro. Proceedings of the National Academy of Sciences 97, 10389–10394 (2000).

29 Yeung, J., et al. Targeting the CSF1/CSF1R axis is a potential treatment strategy for malignant meningiomas. Neuro Oncol 23, 1922–1935 (2021). 10.1093/neuonc/noab075

30 Peyre, M., et al. Meningioma progression in mice triggered by Nf2 and Cdkn2ab inactivation. Oncogene 32, 4264–4272 (2013). 10.1038/onc.2012.436

31 Yeung, J., et al. Targeting the CSF1/CSF1R axis is a potential treatment strategy for malignant meningiomas. Neuro-oncology 23, 1922–1935 (2021).

32 Kenerson, H. L., Sullivan, K. M., Labadie, K. P., Pillarisetty, V. G. & Yeung, R. S. Protocol for tissue slice cultures from human solid tumors to study therapeutic response. STAR protocols 2 (2021).

33 Choudhury, A., et al. Meningioma DNA methylation groups identify biological drivers and therapeutic vulnerabilities. Nat Genet 54, 649–659 (2022). 10.1038/s41588-022-01061-8

34 Bayley, J. C. t., et al. Multiple approaches converge on three biological subtypes of meningioma and extract new insights from published studies. Sci Adv 8, eabm6247 (2022). 10.1126/sciadv.abm6247

35 Youngblood, M. W., et al. STING activation induces cytotoxic and immune responses in meningiomas via inflammatory cell death pathways. Nat Commun 17 (2026). 10.1038/s41467-026-69296-1

36 Ali, H., et al. YBX1&YBX3 as novel targets to potentiate immune checkpoint blockade response in gliomas. Neuro Oncol 28, 159–174 (2026). 10.1093/neuonc/noaf227

37 Sato, A., et al. Immunofluorescence microscopy-based assessment of cytosolic DNA accumulation in mammalian cells. STAR protocols 2 (2021).

